# Decoding and Interpreting Design States from Continuous fMRI during Sketching

**DOI:** 10.64898/2026.12.19.775303

**Authors:** Conor Vedova, Alexa Booras, Young-Eun Lee, Jan Auernhammer, Manish Saggar

## Abstract

Decoding cognitive and behavioral states from continuous functional magnetic resonance imaging (fMRI) presents methodological challenges arising from temporal dependence, hemodynamic delays, class imbalance, and interindividual variability. Here, we present a framework for interpretable cross-subject decoding of continuously annotated fMRI data, using creative problem solving as a naturalistic experimental testbed. The dataset comprises 112 runs from 19 participants performing open-ended design tasks. Two complementary annotation streams captured observable actions (e.g., sketching, writing, and viewing task instructions) from video recordings and reported design states (e.g., searching for ideas, developing ideas, and seeking inspiration) from retrospective think-aloud reports. We trained gated recurrent unit (GRU) models on temporally aligned windows of regional BOLD signals and evaluated generalization using nested participant-held-out cross-validation. Mean participant-level macro ROC AUC reached 0.774 for six action classes and 0.705 for 15 design states, with recurrent models yielding higher design-state AUC point estimates than matched linear decoders. In separate fixed-configuration analyses, all six action classes and 12 of 15 design states exceeded structured temporal surrogates after multiple-comparison correction. Temporal alignment differences were more pronounced at annotated state transitions, where macro AUC was 0.628 and 0.575 for windows providing greater and lesser post-annotation coverage, respectively. Using inspiration-seeking (*inspire*; AUC = 0.829, precision = 0.282, recall = 0.441) as a case study, we applied signed integrated gradients to characterize the spatial and temporal contributions to held-out predictions. Despite prominent visual-network attributions, decoding remained informative after excluding visual-network parcels and retraining (AUC = 0.804). Together, these analyses demonstrate the feasibility of interpretable cross-subject decoding of continuous design activity and provide a methodological framework for evaluating neural decoders in naturalistic experimental settings.

## 1 Introduction

Decoding cognitive and behavioral states from brain activity during continuous, self-directed behavior presents several challenges for computational neuroimaging. Naturalistic experimental paradigms offer opportunities to investigate human cognition beyond highly controlled experimental conditions [20]. Unlike conventional experimental paradigms in which conditions and their timing are externally specified, continuous, self-directed activities involve spontaneously evolving behavioral and cognitive states of variable duration. Creative problem solving provides a particularly interesting example of such activity. Design unfolds through a sequence of actions whose cognitive significance depends on the evolving problem, the current representation, and the designer’s interpretation of what has already been produced. A person can continue drawing while reconsidering an idea, or stop drawing while searching for a new direction. Studying this process therefore requires a distinction between observable behavior and the states that participants report experiencing during that behavior, as well as analytical methods that can accommodate continuous activity without relying on externally imposed trial boundaries.

The present dataset was developed to investigate design activity during ongoing problem solving. Its experimental rationale was introduced in a previous NeuroDesign chapter describing the integration of functional magnetic resonance imaging (fMRI), sketching video, retrospective verbal reports, and time-resolved analysis [3]. The dataset provides two complementary annotation streams: observable actions derived from video recordings of sketching behavior, and reported design states derived from retrospective think-aloud reports. Here, we extend our previous work on the same dataset by developing and systematically evaluating a computational framework for decoding and interpreting these annotations from continuous fMRI recordings.

Previous computational studies have demonstrated the feasibility of identifying cognitive stages during problem solving [2], inferring latent neural states during design ideation [12], and decoding continuous semantic information from fMRI [25]. Research relating brain signals to creativity has also addressed individual creative ability, including prediction from functional connectivity [5]. Our target is complementary to these approaches: rather than inferring latent cognitive states or predicting an individual’s creative ability, we aim to decode time-resolved annotations of what a participant was doing or reported experiencing during a design task. Of particular interest is whether models trained on such annotations generalize to previously unseen participants. We additionally use the annotation *inspire*, defined as returning to the problem for inspiration, as a case study for investigating the spatial and temporal information supporting decoder predictions.

Continuous fMRI decoding presents several methodological challenges. First, the delayed and variable hemodynamic response complicates the temporal alignment of behavioral annotations with measured brain activity [11]. Temporal windows can provide context around an annotated state, but may also encompass neighboring states. Second, overlapping windows share observations, and random partitioning can introduce dependencies between training and evaluation samples. Model selection must therefore be separated from the evaluation of unseen participants [27]. Third, behavioral categories differ substantially in frequency, and participants contribute different numbers of examples of each state. A model may discriminate a class from other classes without reliably identifying it in a multiclass decision. Evaluating continuous decoders therefore requires complementary measures of discrimination and classification performance [22], as well as statistical validation that accounts for the temporal structure of the data.

Beyond predictive performance, an important computational challenge is understanding which spatial and temporal input features contribute to a model’s predictions. Integrated gradients (IG) provide signed feature attributions relative to an explicit reference input [24]. By applying IG to predictions from participant-held-out models, we examine the contributions of individual brain regions and temporal observations to model predictions in unseen participants. We further examine the sensitivity of these attributions to the choice of reference and use network-level feature exclusion and model retraining to investigate the availability of predictive information beyond the designated visual network.

In this study, we present and evaluate a computational framework for interpretable cross-participant decoding of continuously annotated fMRI data. Specifically, we (1) construct a temporal decoding framework for complementary action and design-state annotations; (2) evaluate its generalization using nested participant-held-out cross-validation, matched linear baselines, and structured temporal surrogate analyses; (3) examine the sensitivity of decoding to temporal alignment, including at transitions between annotated states; and (4) characterize the spatial and temporal contributions to held-out predictions using signed integrated gradients and network-level feature exclusion. Together, these analyses provide a methodological framework for investigating neural decoding during continuous, self-directed behavior, using creative problem solving as an experimental testbed.

## 2 Methods

### 2.1 Participants and experimental paradigm

The experimental paradigm was developed to investigate continuous, self-directed design activity during creative problem solving and was previously introduced in Auernhammer et al. [3]. Participants were asked to generate as many solutions as possible to open-ended design problems using an MRI-compatible sketching tablet while undergoing fMRI. Brain activity and sketching behavior were recorded simultaneously. Following scanning, participants reviewed videos of their own sketching and described their design process using a retrospective think-aloud protocol (Figure 1).

**Figure 1:**
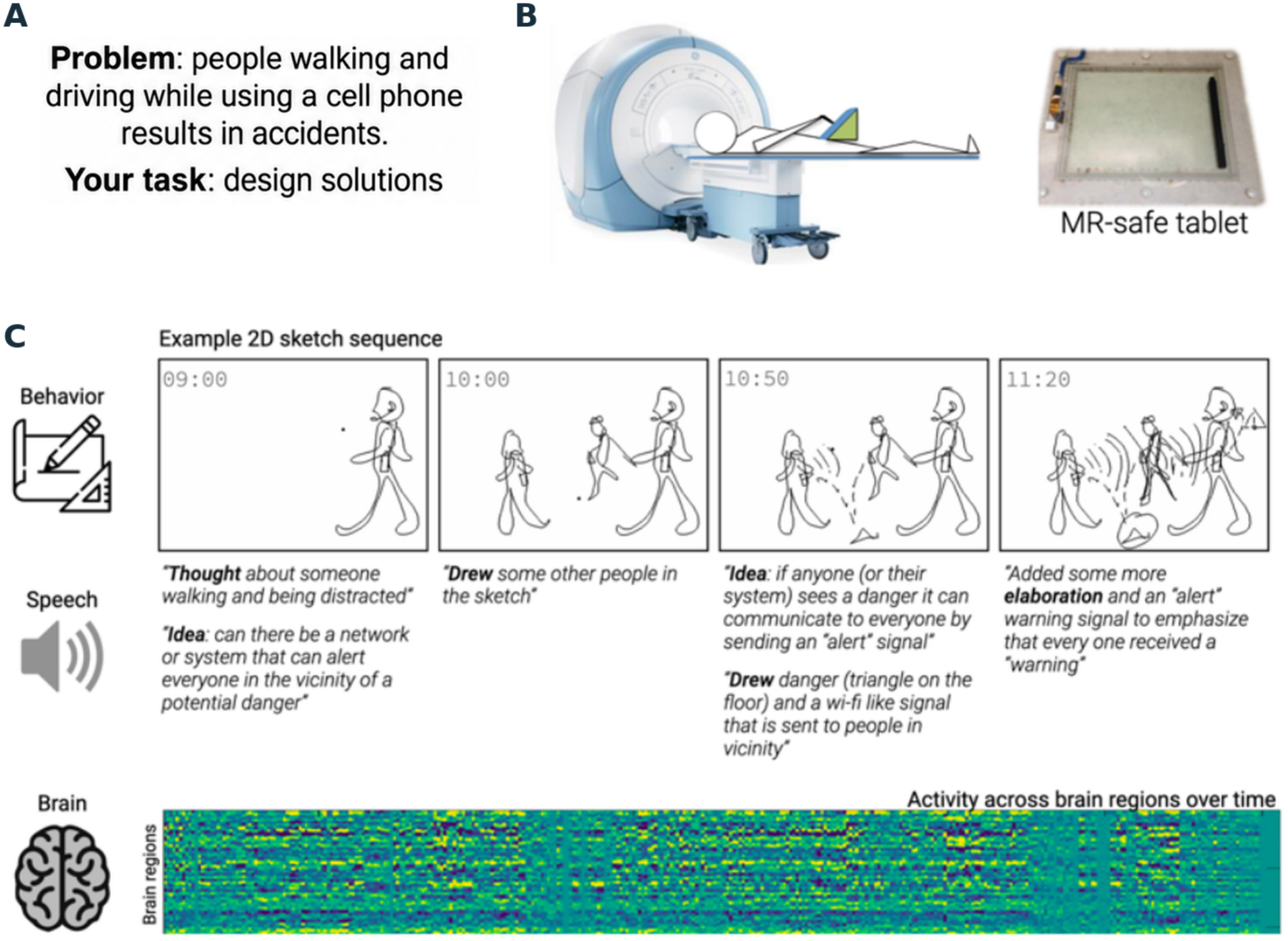
Experimental paradigm and multimodal annotation framework. Participants generated solutions to three open-ended design challenges while undergoing fMRI. (A) Example instructions for the *car* design task. (B) MRI scanner and MRI-compatible sketching tablet. (C) Complementary data streams comprising screen recordings of sketching behavior, retrospective think-aloud descriptions, and continuous fMRI measurements. Observable action labels were derived from the screen recordings, whereas design-state labels were derived from the retrospective verbal reports. The experimental paradigm was previously introduced in Auernhammer et al. [3].

The dataset comprised 19 participants, each completing three design challenges (*car*, *mask*, and *slide*), with two runs per challenge. The task instructions are provided in Supplementary Section A. Of the 114 acquired runs, 112 were retained for analysis following the exclusion of two runs due to MRI acquisition errors. Each retained run comprised 270 volumes at a repetition time (TR) of 2 s, yielding a total of 16.8 h of continuous fMRI recordings.

### 2.2 MRI acquisition and preprocessing

Functional MRI data were acquired at Stanford University’s Center for Cognitive and Neurobiological Imaging using a 3 T GE SIGNA UHP scanner with a 32-channel head coil and a multiband, multi-echo echo-planar imaging sequence (TR = 2 s; four echoes; 2.4 mm isotropic voxels). T1-weighted structural images and EPI references with opposing phase-encoding directions were also acquired. Detailed acquisition parameters are provided in Supplementary Section J.

Functional images underwent slice-timing correction using AFNI [8], followed by multi-echo combination and ICA-based denoising using tedana [9, 15, 16]. Subsequent preprocessing using fMRIPrep (version 20.2.5) included anatomical processing, susceptibility distortion correction, head-motion correction, functional-to-anatomical coregistration, and spatial normalization [10].

Post-processing was performed using XCP-D (version 0.3.2) [19], including linear detrending and 36-parameter nuisance regression. Volumes with framewise displacement exceeding 0.2 mm were excluded from nuisance regression and subsequently interpolated in the residual time series to preserve temporal continuity. On average, 2.0% of volumes per participant were interpolated. Additional motion quality-control statistics are provided in Supplementary Section J.

Regional BOLD time series were extracted using the 400-parcel Schaefer cortical atlas [23], with parcels assigned to seven canonical functional networks [28]. Each parcel time series was standardized within each run before constructing model input windows.

### 2.3 Behavioral and design-state annotations

Two complementary annotation streams were constructed from the same experimental recordings, providing distinct targets for supervised decoding.

#### Action annotations

Observable actions were manually coded from screen recordings of participants’ interactions with the sketching tablet. Six action categories were included in the decoding analysis: *write*, *sketch*, *new page*, *view problem*, *back*, and *stall*. A researcher identified the temporal boundaries and category of each action, and a separate member of the research team manually reviewed the timestamps and their alignment with the video. Initial task instructions were coded separately and excluded from classification. The complete action codebook is provided in Supplementary Table S11.

#### Design-state annotations

Following scanning, participants completed a retrospective think-aloud session lasting approximately 1.5 h, during which they reviewed their sketching recordings and described their ongoing design process. The resulting transcripts were prepared for manual coding by grouping related statements into segments. Each segment was assigned a design-state category and associated with the corresponding time interval in the original sketching recording.

The design-state vocabulary comprised 15 categories representing different aspects of the reported design process, including searching for ideas (*search*), developing ideas (*develop*), reframing the problem (*identify*), and returning to the problem for inspiration (*inspire*). The complete vocabulary and category definitions are provided in Supplementary Table S12.

Because the sketching recordings were synchronized with fMRI acquisition, annotations could be mapped onto the corresponding 2-s TRs. A separate member of the research team manually reviewed the annotation timestamps and their alignment with the recordings. Importantly, design-state annotations refer to the time of the original design activity being described, rather than the time of the retrospective verbal report. Unclassifiable segments were excluded from the classification vocabulary.

Although the two annotation streams describe the same underlying activity and may share information, they provide distinct decoding targets: observable behavior and retrospectively reported design states.

### 2.4 Temporal window construction and label alignment

To incorporate temporal context into the decoding framework, each run was segmented into overlapping windows of *L* = 10 TRs (20 s), with a stride of one TR (2 s). Each input window was represented as *X_i_* ∊ ℝ^10^*^×^*^400^. Windows did not cross run boundaries. Because neighboring windows shared nine observations, window counts represent model inputs rather than independent behavioral events.

The relationship between the timing of an annotated state and its associated BOLD signal depends on the delayed and variable hemodynamic response [11]. We therefore considered two temporal alignments that differed in the amount of pre- and post-annotation BOLD information provided to the decoder.

#### Early-target alignment

For a window beginning at zero-based run index *τ*, the target label was defined by the annotation at *τ* + 2, corresponding to the third input position. This alignment provided two observations before the labeled TR and seven observations after it, spanning −4 to +14 s relative to the annotation (Figure 2A). This was the primary alignment, selected to provide pre-annotation context and coverage of the expected delayed BOLD response. For the matched single-TR linear decoder, the input was the observation at *τ* + 5, corresponding to a three-TR (6-s) hemodynamic lag.

**Figure 2:**
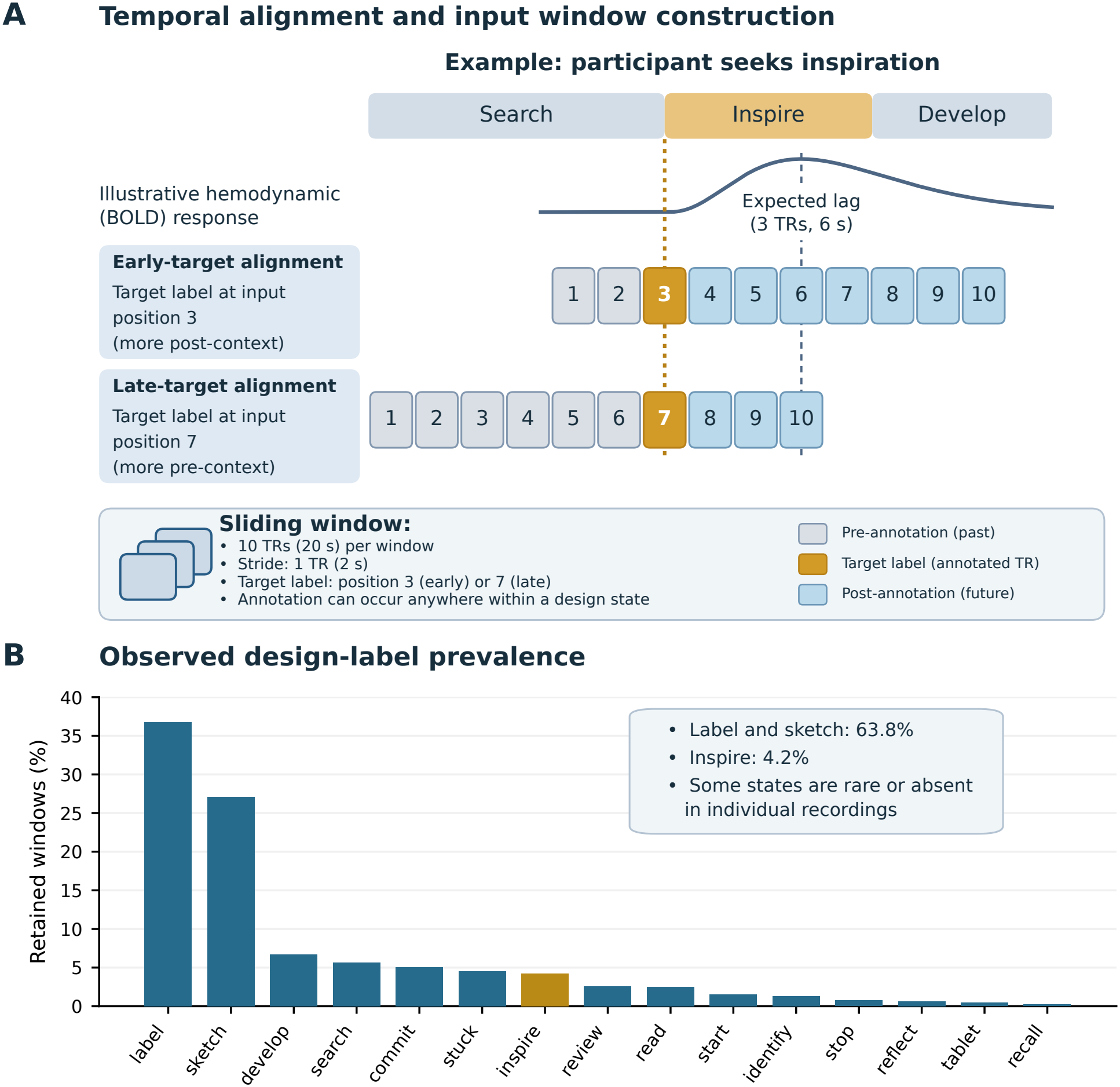
Temporal alignment and design-state distribution. (A) Construction of the two temporal alignments. A 10-TR (20-s) sliding window (stride 1 TR = 2 s) is used to predict the design state of the annotated TR, placed at input position 3 (early-target) or 7 (late-target). The top illustrates an example sequence and an illustrative hemodynamic (BOLD) response with an expected lag of 3 TRs (6 s). The target annotation can occur anywhere within an annotated state, not only at state onsets. (B) Distribution of design-state annotations across all retained windows (N=29,161) from 19 participants.

#### Late-target alignment

To examine sensitivity to temporal context, an alternative alignment assigned the target label at *τ* + 6, corresponding to the seventh input position. The resulting window spanned −12 to +6 s relative to the annotation, providing greater pre-annotation and less post-annotation coverage.

Neither alignment assumes that the annotated state persists throughout the entire input window or that the hemodynamic response is identical across brain regions or participants. Because both alignments include observations following the target annotation and normalization uses the complete run, these analyses constitute offline decoding rather than prospective or real-time prediction.

The primary alignment yielded 28,578 action windows and 29,161 design-state windows, with substantial variation in class prevalence (Figure 2B). Of the design-state windows, 1,225 (4.2%) were associated with *inspire*.

### 2.5 Temporal decoding architecture and baseline models

Separate models were trained to decode the six action classes and 15 design-state classes. The same architecture was evaluated under both temporal alignments described in Section 2.4. Each input window *X_i_* ∈ ℝ^10×400^ was associated with a target label *y_i_* and a participant. The network first applied a learned linear projection from 400 parcels to 16 features independently at each input position. The resulting sequence was processed by a single-layer, unidirectional gated recurrent unit (GRU) with 32 hidden units [7]. The final recurrent hidden state was passed through a dropout layer with probability 0.5 and a linear classification layer producing *K* class logits, where *K* denotes the number of classes. Class probabilities were obtained using the softmax function. The parcel projection was learned jointly with the recurrent model (Figure 3).

**Figure 3:**
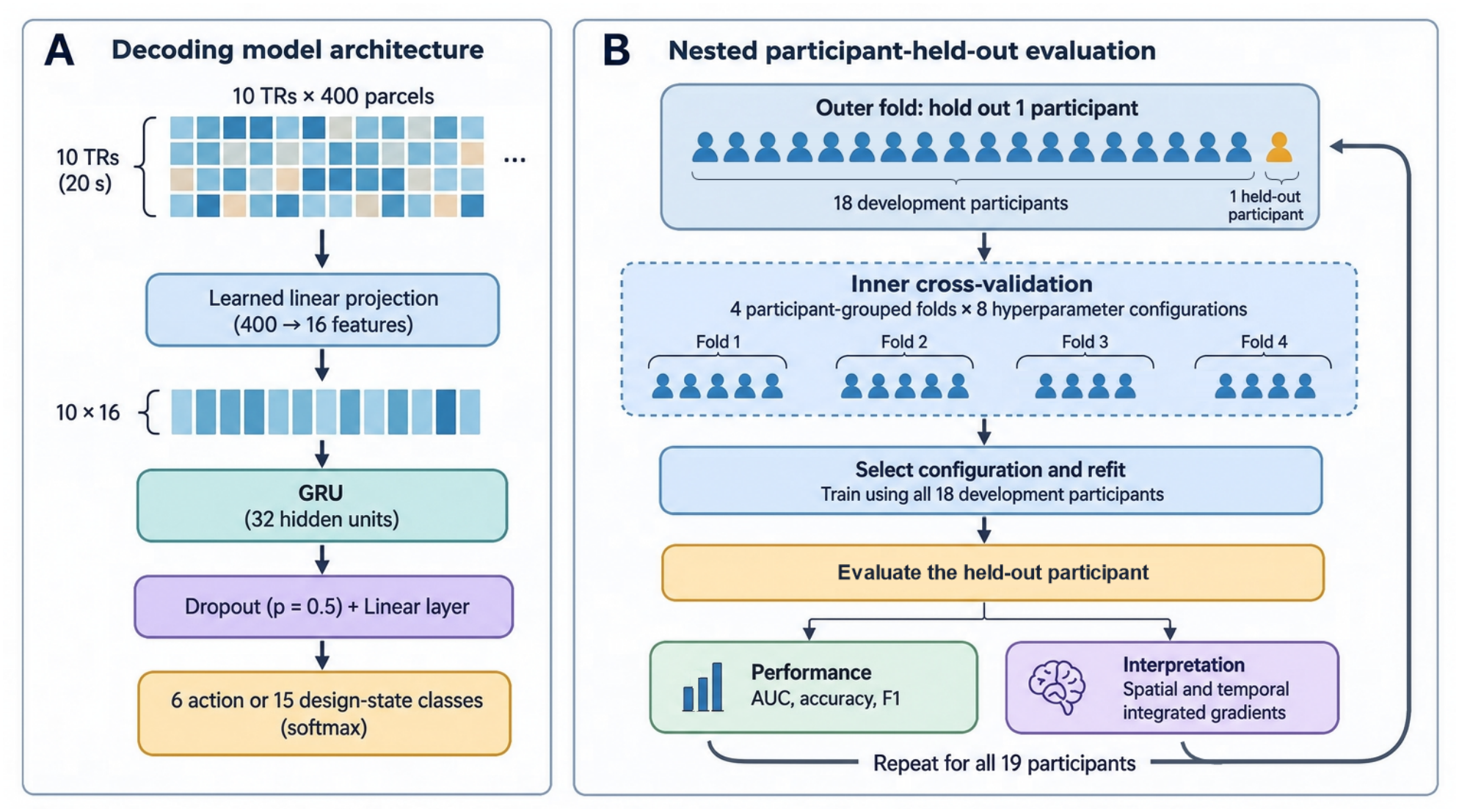
Decoding model and nested participant-held-out evaluation. (A) Each input window contains ten TRs of 400 parcel values, standardized within run. A learned parcel projection, a compact GRU, and a final linear layer produce class probabilities. (B) In the nested evaluation, all windows from one participant are held out together. Candidate configurations are compared on inner participant-grouped folds of the remaining participants. The selected configuration is refit on all development participants and evaluated on the held-out participant. Signed integrated gradients (IG) are computed with each participant’s held-out model.

To account for class imbalance, models were trained using class-weighted cross-entropy, with weights proportional to *N_c_*^−1/2^, where *N_c_* denotes the number of examples of class *c* in the training partition. The architecture, sequence length, and other model development decisions were determined without using outer-fold test results. Learning rate and weight decay were selected using inner validation folds. Additional implementation details, including the optimizer, learning rate schedule, training budget, and exponential moving average (EMA) of model weights, are provided in Appendix H.

#### Baseline models

We evaluated three baseline approaches. A majority-class baseline assigned all evaluation windows to the most frequent class among the development participants. For the primary design-state decoding task, we additionally evaluated two matched multinomial logistic regression models with L2 regularization. The single-TR model used the 400 parcel values at the adopted three-TR hemodynamic lag (6 s after the target annotation). The multi-TR model used the entire ten-TR window, flattened into a 4,000-dimensional feature vector.

Both linear models used the same input windows, target labels, outer participants, and inner validation partitions as the corresponding GRU. Regularization strength was selected using inner subject-mean AUC from a fixed grid (Appendix H). These comparisons allowed us to evaluate decoding from a single lag-aligned observation, a linear representation of the complete temporal window, and a nonlinear recurrent representation of that window.

### 2.6 Cross-participant evaluation and performance metrics

To evaluate generalization to unseen participants while avoiding dependencies between overlapping training and test windows, we employed nested participant-held-out cross-validation [27]. The outer evaluation comprised 19 folds, each withholding one participant and all corresponding windows. The remaining 18 participants formed the development set. Within each outer fold, four participant-grouped inner folds were used to evaluate eight candidate learning rate and weight decay configurations.

For each candidate configuration, inner validation discrimination was averaged across participants with equal participant weight. Configuration selection was based on the mean of the final ten scheduled validation evaluations. A new model was then fitted using all 18 development participants and a fixed training budget. The final EMA model weights were used to generate predictions for the held-out participant. This procedure was repeated for all 19 participants, ensuring that each participant was excluded from both model fitting and hyperparameter selection for their evaluation (Figure 3).

#### Discrimination and classification performance

Our primary performance metric was the area under the receiver operating characteristic curve (ROC AUC). One-versus-rest AUC was computed separately for each class within each held-out participant. A class was considered evaluable for a participant only when both positive and negative examples were available. Class-level AUC was summarized by averaging across evaluable participants with equal weight. Overall performance was summarized by first averaging across evaluable classes within each participant and then averaging equally across participants. This approach avoids pooling probabilities generated by different outer-fold models and prevents participants with more windows from dominating the primary performance estimates.

For multiclass classification, each window was assigned the class with the highest predicted probability. We report pooled accuracy, balanced accuracy, and macro F1, together with class-specific precision, recall, average precision, and support. We also report the number of predicted windows and evaluable participants for each class. Metrics averaged across participants rather than pooled across windows are explicitly identified as participant means. Precision was undefined when a class was never predicted, and recall was undefined when a class was absent. Discrimination and classification metrics were considered jointly because substantial class imbalance can obscure the practical interpretation of ROC AUC alone [22].

Descriptive 95% percentile intervals were estimated using 20,000 participant-level bootstrap resamples of the saved held-out predictions (Appendix H). Class rankings were based on mean participant-level AUC, and subsequent examination of the highest-ranking classes was exploratory.

#### Decoding at state transitions

To examine performance at annotated design-state boundaries, we additionally evaluated windows whose target annotation differed from the immediately preceding known annotation within the same run. Both correctly and incorrectly classified windows were retained. We compared performance at these transition onsets under both temporal alignments, using participant-level macro AUC and, for *inspire*, pooled one-versus-rest AUC. Additional details are provided in Appendix D.2.

### 2.7 Statistical validation using temporal surrogates

To assess whether decoding performance exceeded that expected under disrupted temporal correspondence between BOLD signals and annotations, we constructed structured label-shift surrogates for the primary action and design-state decoding tasks.

Given the computational cost of repeated nested cross-validation, this analysis used a fixed model configuration while retaining the architecture, training procedure, input windows, and 19 participant-held-out evaluation folds of the primary analysis. The fixed optimization settings were not retuned against the observed or surrogate results. Unshifted fixed-configuration models were fitted separately to provide the observed reference statistics for this analysis (Appendix G).

For each surrogate, annotation sequences were circularly shifted independently within each participant and run, while input features and participant partitions remained unchanged. Shifts were at least 30 retained window positions in either direction, preserving within-run class frequencies and circular label ordering while disrupting the original feature–label alignment. Because offsets were defined over retained windows, rather than the complete original TR sequence, gaps introduced by annotation exclusions were not reconstructed.

We generated 199 action and 300 design-state surrogates. For each surrogate, all 19 outer models were refitted using the fixed configuration, without additional hyperparameter or stopping-step selection.

The primary test statistic was the mean participant-level macro AUC. For an observed fixed-model statistic *T*_0_ and *M* surrogate statistics *T_m_*, the empirical upper-tail probability was computed as

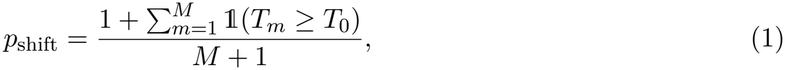

where *M* = 199 for action decoding and *M* = 300 for design-state decoding.

Holm correction was applied across the two task-level comparisons. Secondary class-wise tests used separate Holm correction families for the six action classes and 15 design states. The resulting probabilities characterize the fixed-configuration decoding pipeline under the specified temporal surrogate procedure, rather than the original nested hyperparameter-search pipeline.

### 2.8 Visual-network feature exclusion

To examine the availability of predictive information outside the designated visual network, we performed a targeted feature-exclusion analysis. All 61 Schaefer parcels assigned to the visual network were removed from the input representation, leaving 339 cortical parcels.

The reduced-input GRU was trained from scratch using the same 29,161 design-state windows, target labels, participant partitions, nested hyperparameter-search procedure, and training budget as the full model under the primary temporal alignment. Performance comparisons therefore used identical held-out observations and were paired across participants.

This analysis assesses the information available in the retained parcel representation after retraining, rather than the effect of perturbing visual-network inputs to an already trained model. Class-wise performance differences were evaluated descriptively.

### 2.9 Spatiotemporal model attribution

To interpret the spatial and temporal input features supporting model predictions, we employed integrated gradients (IG) [24]. For an input window *X* with target class *c*, let *f_c_*(*X*) denote the corresponding model logit and *B* denote a reference input of the same dimensions. The attribution associated with input position *t* and parcel *p* is given by

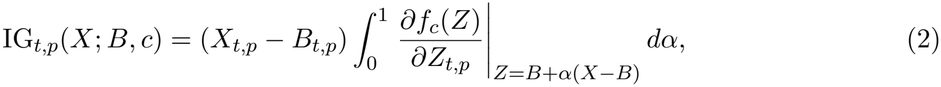

where *α* ∊ [0, 1] parameterizes a straight-line path from the reference input to the observed window. The resulting attribution matrix has the same dimensions as the input window, with one signed attribution value per parcel and temporal observation.

Positive and negative attributions correspond to contributions toward increasing and decreasing the target class logit, respectively, relative to the reference input. For the exact integral, the sum of all attributions equals the difference in the target logit between the observed and reference inputs,

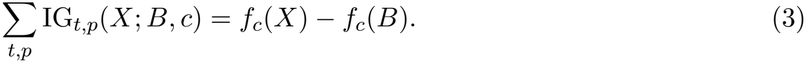

The integral was approximated using 64 midpoint integration steps. All attributions were computed using the final EMA model that excluded the participant whose data were being explained. The primary reference was an all-zero input in standardized feature space, corresponding to the within-run mean of each parcel. Attribution signs were preserved throughout the analysis. Numerical completeness and sensitivity to alternative run-start references were assessed as described in Appendices H and I.3.

#### Attribution cohorts

We used *inspire*, the highest-ranking design state by mean participant-level AUC in the primary analysis, as a case study for model interpretation. The primary full-model attribution analysis included 540 correctly classified *inspire* windows from 18 participants, out of 1,225 true-*inspire* windows.

To compare the full and visual-network exclusion models, we restricted the attribution analysis to the 317 *inspire* windows that were correctly classified by both models, contributed by 15 participants. This matched cohort ensured that differences between the attribution maps were not attributable to differences in the selected input windows or contributing participants.

#### Attribution aggregation

Let *W_s,c_* denote the eligible windows for participant *s* and class *c*, and let *S_c_* denote the set of participants with at least one eligible window. Signed attributions were first averaged across windows within each participant and then averaged across participants with equal weight:

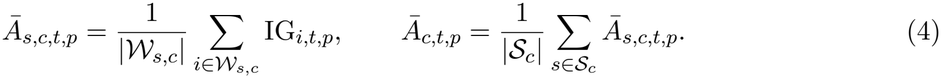

This aggregation yields a group-level spatiotemporal attribution matrix while preventing participants with more eligible windows from disproportionately influencing the resulting maps.

#### Spatial attribution

To characterize the spatial distribution of feature contributions, signed group-level attributions were summed across the ten input positions:

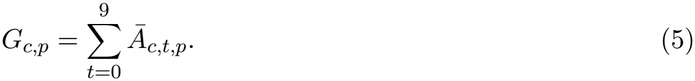

The resulting parcel-wise values were projected onto the fsaverage5 cortical surface. For each functional network *V*, we computed the mean signed attribution and mean absolute attribution magnitude across its constituent parcels:

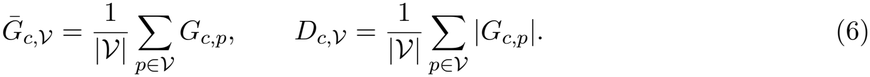

Because absolute values were computed after signed aggregation and temporal summation, positive and negative contributions could cancel across windows, participants, and input positions. These summaries therefore characterize the magnitude and direction of the group-level attribution pattern rather than the mean absolute attribution of individual windows.

#### Temporal attribution

To examine the temporal distribution of feature contributions, signed group-level attributions were instead summed across parcels at each input position:

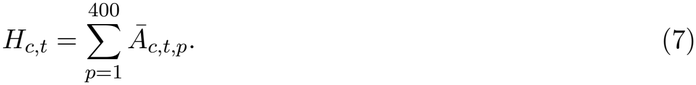

Temporal attribution profiles were compared across the two label alignments using the corresponding full-parcel GRU models. Each alignment retained its own correctly classified *inspire* cohort: 540 windows from 18 participants under the early-target alignment and 531 windows from 18 participants under the late-target alignment. These cohorts were not matched across alignments.

Temporal profiles were examined both as a function of input position and relative to the target annotation. No amplitude normalization or absolute value transformation was applied. We additionally examined the temporal location of each participant’s maximum signed contribution.

To assess sensitivity to state duration and annotation boundaries, the same temporal aggregation was applied to windows corresponding to transitions into *inspire*, considering both correctly classified onsets and all eligible onsets regardless of classification outcome (Appendix E). Descriptive bootstrap intervals and plotting details are provided in Appendix H.

## 3 Results

### 3.1 Cross-participant decoding of continuous actions and design states

We first evaluated whether continuously annotated actions and design states could be decoded from fMRI recordings of previously unseen participants. Under the primary temporal alignment, the analysis included 28,578 action windows and 29,161 design-state windows from 19 participants. Design-state prevalence varied substantially across categories (Figure 2B). The two most frequent categories, *label* and *sketch*, together accounted for approximately 64% of windows, whereas *inspire* accounted for approximately 4.2%. Several categories were rare or absent in individual participants. Despite these differences in class prevalence, the GRU models achieved mean participant-level macro ROC AUCs of 0.774 for action decoding and 0.705 for design-state decoding (Table 1). Multiclass recognition was more limited for design states, with pooled accuracy and balanced accuracy of 41.99% and 15.49%, respectively.

**Table 1:** Cross-participant decoding performance under the primary temporal alignment. Macro AUC is averaged equally across participants, with descriptive 95% participant-level bootstrap intervals in brackets. Accuracy, balanced accuracy, and macro F1 are pooled across held-out windows. Accuracy and balanced accuracy are expressed as percentages.

| Task | Windows | Macro AUC [95% interval] | Acc. | Bal. acc. | F1 |
|---|---|---|---|---|---|
| Action | 28,578 | 0.774 [0.723, 0.814] | 50.64 | 38.60 | 0.388 |
| Design | 29,161 | 0.705 [0.667, 0.736] | 41.99 | 15.49 | 0.146 |

#### Class-specific decoding performance

Discrimination performance varied considerably across design states (Figure 4A). The five highest mean participant-level AUCs were obtained for *inspire*, *read*, *identify*, *label*, and *review*. Figure 4A presents the 11 categories meeting the minimum prevalence and participant-coverage criteria, while Supplementary Table S2 reports results for all 15 categories.

**Figure 4:**
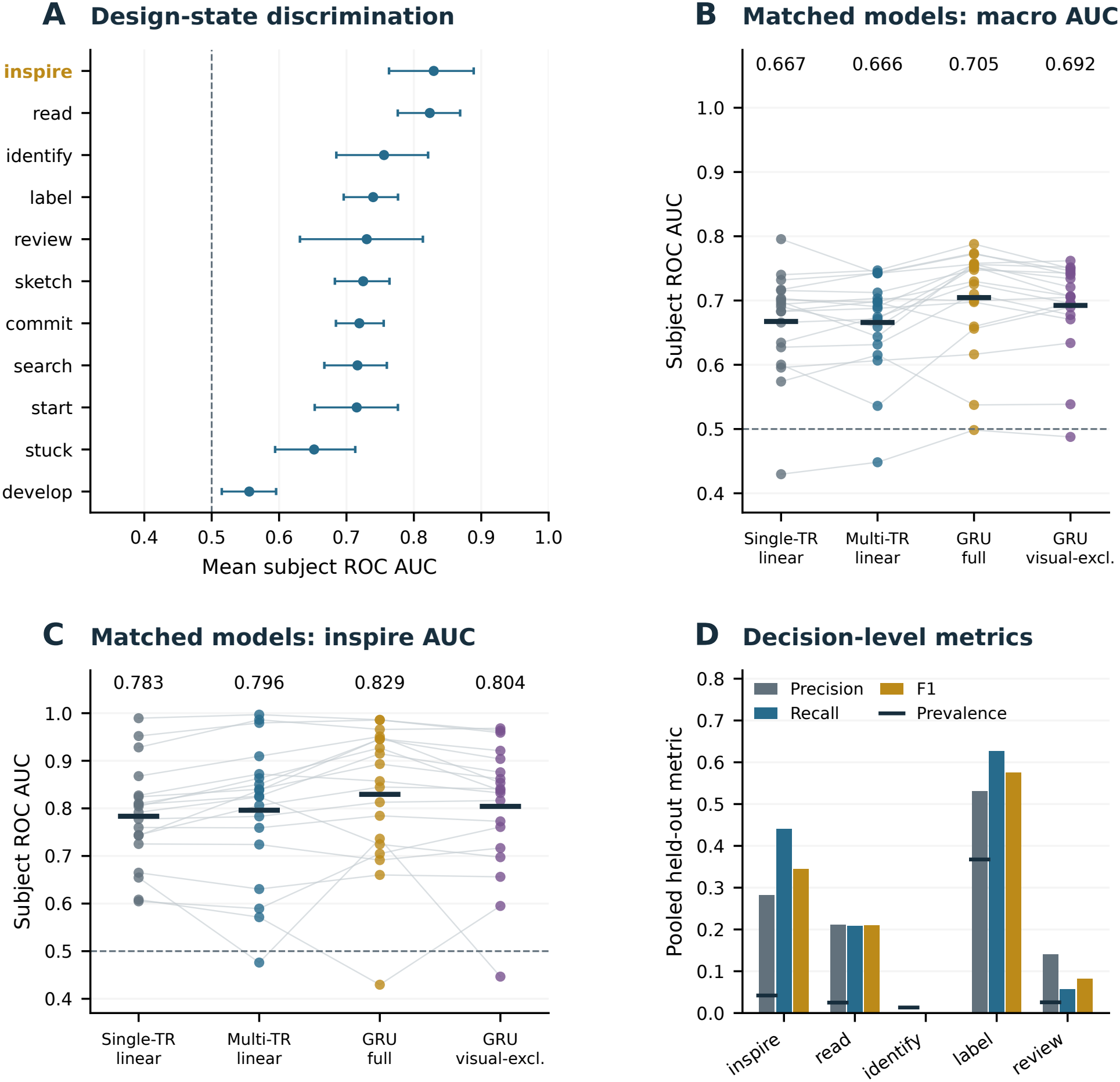
Cross-participant decoding performance and model comparisons. (A) Mean participant-level one-versus-rest ROC AUC for 11 design-state categories meeting the display criteria of at least 1% of retained windows and representation in at least ten participants. Error bars indicate 95% participant-level bootstrap intervals. Complete class-wise results are provided in Supplementary Table S2. (B) Participant-level macro AUC for the single-TR linear decoder, multi-TR linear decoder, full GRU, and GRU retrained after visual-network parcel exclusion. Points and connecting lines represent individual participants, and horizontal markers indicate group means. Both GRUs were evaluated on identical held-out observations using 400 and 339 parcels, respectively. (C) Corresponding AUC for *inspire*. (D) Pooled precision, recall, and F1 for the five highest-ranking design-state categories. Horizontal ticks indicate class prevalence, providing a reference for precision under random predictions independent of the true labels. Dashed lines in (A–C) indicate chance-level AUC (0.5). All predictions were obtained from participant-held-out models.

The *inspire* category achieved the highest observed mean participant-level AUC of 0.829 (descriptive 95% interval: 0.763–0.889), with 12 of 19 participants achieving an AUC of at least 0.8. Individual participant AUCs ranged from 0.430 to 0.986, reflecting substantial interindividual variability in decoding performance.

Despite the relatively high AUC, pooled precision and recall for *inspire* were 28.2% and 44.1%, respectively, with an F1 score of 0.344 (Figure 4D). Nevertheless, precision was approximately 6.7 times the observed class prevalence. Pooled average precision was 0.257, compared with a prevalence of 0.042. Eighteen of the 19 participants had at least one correctly classified *inspire* window.

The distinction between discrimination and multiclass recognition was also apparent for other design states. For example, *identify* achieved a mean participant-level AUC of 0.756 but had no correct multiclass predictions, while *read* achieved an AUC of 0.824 with a recall of 20.9%. These results demonstrate that class-specific discrimination does not necessarily translate into reliable multiclass recognition under substantial class imbalance.

#### Comparison with linear decoders

To examine the contribution of recurrent modeling, we compared the GRU with matched single-TR and multi-TR multinomial logistic regression models. All three models were evaluated using identical held-out observations and participant partitions under the primary temporal alignment.

The GRU achieved a higher mean participant-level macro AUC (0.705) than either the single-TR (0.667) or multi-TR (0.666) linear decoder (Figure 4B). A similar pattern was observed for *inspire*, with AUCs of 0.783, 0.796, and 0.829 for the single-TR, multi-TR, and recurrent models, respectively (Figure 4C). However, the relative performance of the models depended on the evaluation metric. Mean participant-level balanced accuracy was higher for the multi-TR linear decoder (0.202) than for the GRU (0.183).

The majority-class baseline achieved a pooled design-state accuracy of 36.74%, compared with 41.99% for the GRU. The descriptive bootstrap interval for the participant-level accuracy gain over the majority-class baseline included zero. Both linear decoders selected the strongest regularization available in the tested grid in all 19 outer folds.

Together, these comparisons indicate that cross-participant discrimination of design states is achievable using both linear and nonlinear decoders. Although the recurrent model yielded higher AUC point estimates, its advantage was not consistent across all performance metrics.

### 3.2 Decoding performance exceeds structured temporal nulls

To assess whether the observed decoding performance could be explained by the temporal structure of the data alone, we evaluated separately fitted, fixed-configuration models against within-run label-shift surrogates. Both the action and design-state decoders exceeded all corresponding surrogate scores (Table S8; Figure 5).

**Figure 5:**
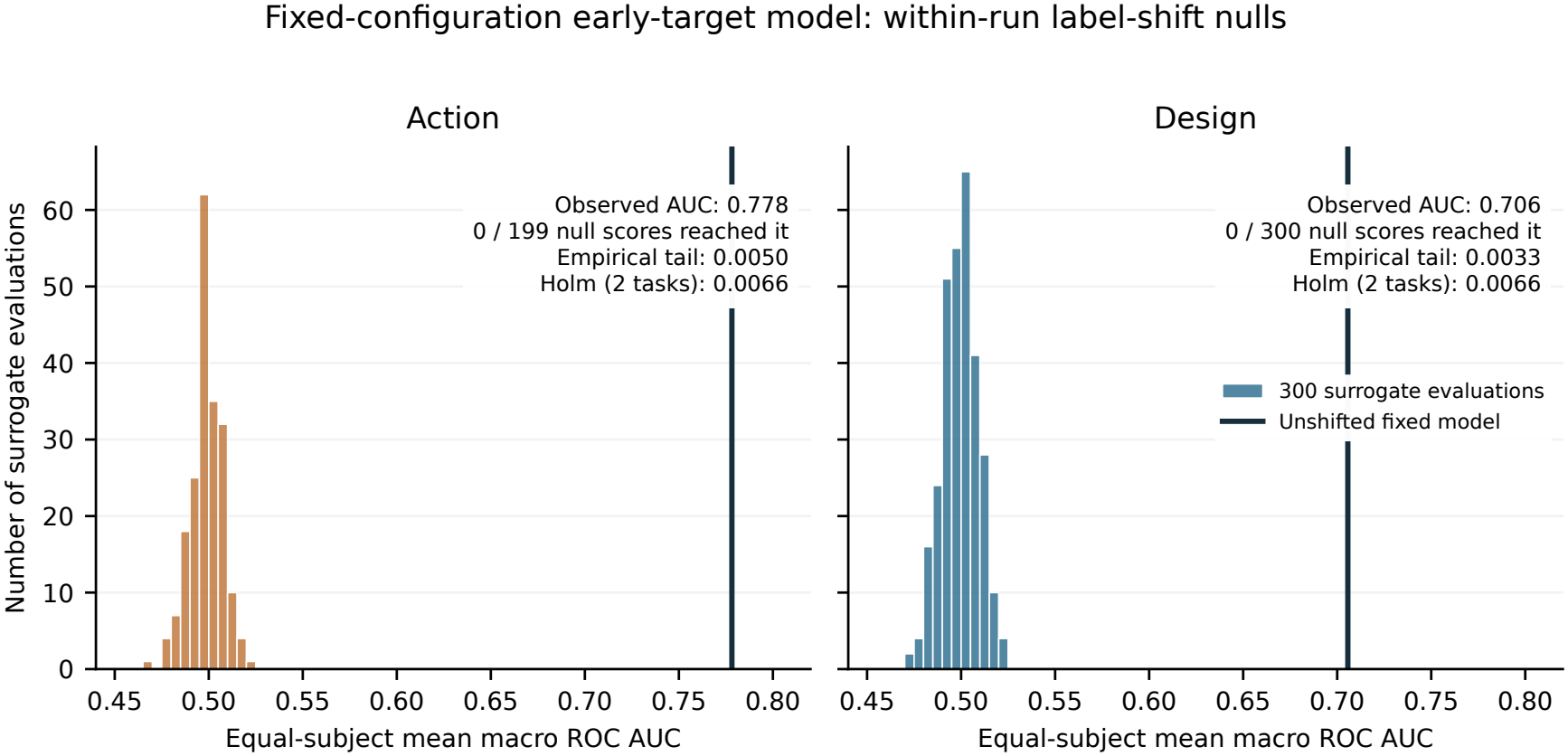
Statistical validation using structured temporal surrogates. Histograms show the distribution of mean participant-level macro ROC AUC following within-run circular label shifts for action decoding (199 surrogates) and design-state decoding (300 surrogates). Vertical lines indicate the observed AUCs of separately fitted, unshifted fixed-configuration models (0.7782 and 0.7057, respectively). None of the surrogate scores reached the corresponding observed AUC, yielding Holm-adjusted empirical upper-tail probabilities of 0.0066 for both tasks. Each surrogate evaluation involved 19 participant-held-out model refits. These results are conditional on the specified temporal surrogate procedure and fixed model configuration.

Mean participant-level macro AUC was 0.7782 for action decoding and 0.7057 for design-state decoding, compared with surrogate means of 0.4987 and 0.4997, respectively. None of the 199 action or 300 design-state surrogates reached the corresponding observed AUC. The empirical upper-tail probabilities were *p*_shift_ = 0.0050 for action decoding and 0.0033 for design-state decoding, with Holm-adjusted values of 0.0066 for both tasks.

At the class level, all six action categories and 12 of the 15 design-state categories exceeded their corresponding temporal nulls after within-task Holm correction (Supplementary Table S7). The three design states that did not reach the corrected significance threshold were *reflect*, *tablet*, and *recall*.

For *inspire*, the fixed-configuration model achieved a mean participant-level AUC of 0.835, compared with a surrogate mean of 0.501. None of the 300 surrogate scores reached the observed AUC, yielding an empirical upper-tail probability of 0.0033 (Holm-adjusted *p*_shift_ = 0.0498).

Together, these results provide complementary statistical evidence that cross-participant decoding performance depends on the temporal correspondence between fMRI signals and behavioral annotations, beyond that expected under the specified label-shift null model.

### 3.3 Sensitivity of decoding to temporal alignment

We next examined how the temporal alignment between BOLD measurements and target annotations influenced cross-participant decoding. The two alignments provided different amounts of pre- and post-annotation temporal context while retaining the same window length and model architecture.

Across all retained windows, design-state decoding performance was similar under the early-target and late-target alignments, with mean participant-level macro AUCs of 0.705 and 0.702, respectively. The corresponding action-decoding AUCs were 0.774 and 0.794. For *inspire*, mean participant-level AUC was 0.829 under the early-target alignment and 0.813 under the late-target alignment. Both alignments identified the same five design states as having the highest AUCs, although their rank ordering differed (Appendix D).

Differences between the two alignments were more pronounced when decoding at transitions between annotated design states. This analysis included 2,705 and 2,691 transition onsets under the early-target and late-target alignments, respectively. Mean participant-level macro AUC was 0.628 for the early-target alignment and 0.575 for the late-target alignment (Table S5).

For transitions into *inspire*, pooled one-versus-rest AUC was 0.760 under the early-target alignment and 0.615 under the late-target alignment, based on 137 and 136 positive examples, respectively. Unlike the all-window class-specific AUCs, these onset-specific AUCs were computed by pooling predictions across held-out participants.

These descriptive comparisons suggest that temporal window placement may be particularly consequential when decoding at annotated state boundaries. The alignment providing greater post-annotation coverage yielded higher transition-onset AUCs, despite relatively similar overall design-state decoding performance. Because the two alignments used overlapping recordings but slightly different sets of eligible windows and onsets, these results characterize sensitivity to temporal alignment rather than establish an optimal alignment.

### 3.4 Spatial attribution and visual-network feature exclusion

To characterize the spatial information supporting decoder predictions, we examined signed integrated gradients (IG) using *inspire* as a case study. In the full-model cohort of 540 correctly classified windows from 18 participants, visual-network parcels showed prominent positive contributions to the target class logit. The three parcels with the largest absolute time-summed group attributions were right-hemisphere visual parcels 202, 206, and 209 (Figure S7).

The visual network exhibited the highest mean absolute attribution magnitude per parcel (0.0404), followed by the dorsal attention (0.0219), salience/ventral attention (0.0194), and somatomotor (0.0167) networks. These values represent the magnitude of the signed, time-summed group attribution maps in class-logit attribution units.

Given the prominent visual-network contributions, we examined whether predictive information remained available outside the designated visual-network parcels. Retraining the GRU after excluding all 61 visual-network parcels yielded a mean participant-level macro AUC of 0.692, compared with 0.705 for the full model. For *inspire*, the corresponding AUCs were 0.804 and 0.829 (Figure 4B,C), with paired mean differences of −0.0122 and −0.0253 for macro and *inspire* AUC, respectively. Thus, design-state discrimination remained informative using the 339 retained parcels, although AUC point estimates were lower. Complete class-wise comparisons are provided in Figure S6 and Table S9.

To examine changes in the spatial attribution patterns following feature exclusion, we compared the two models using the same 317 *inspire* windows correctly classified by both models, contributed by 15 participants (Figure 6). Visual-network parcels dominated the positive attribution rankings in the full model, whereas somatomotor and dorsal attention parcels were prominent in the retrained model.

**Figure 6:**
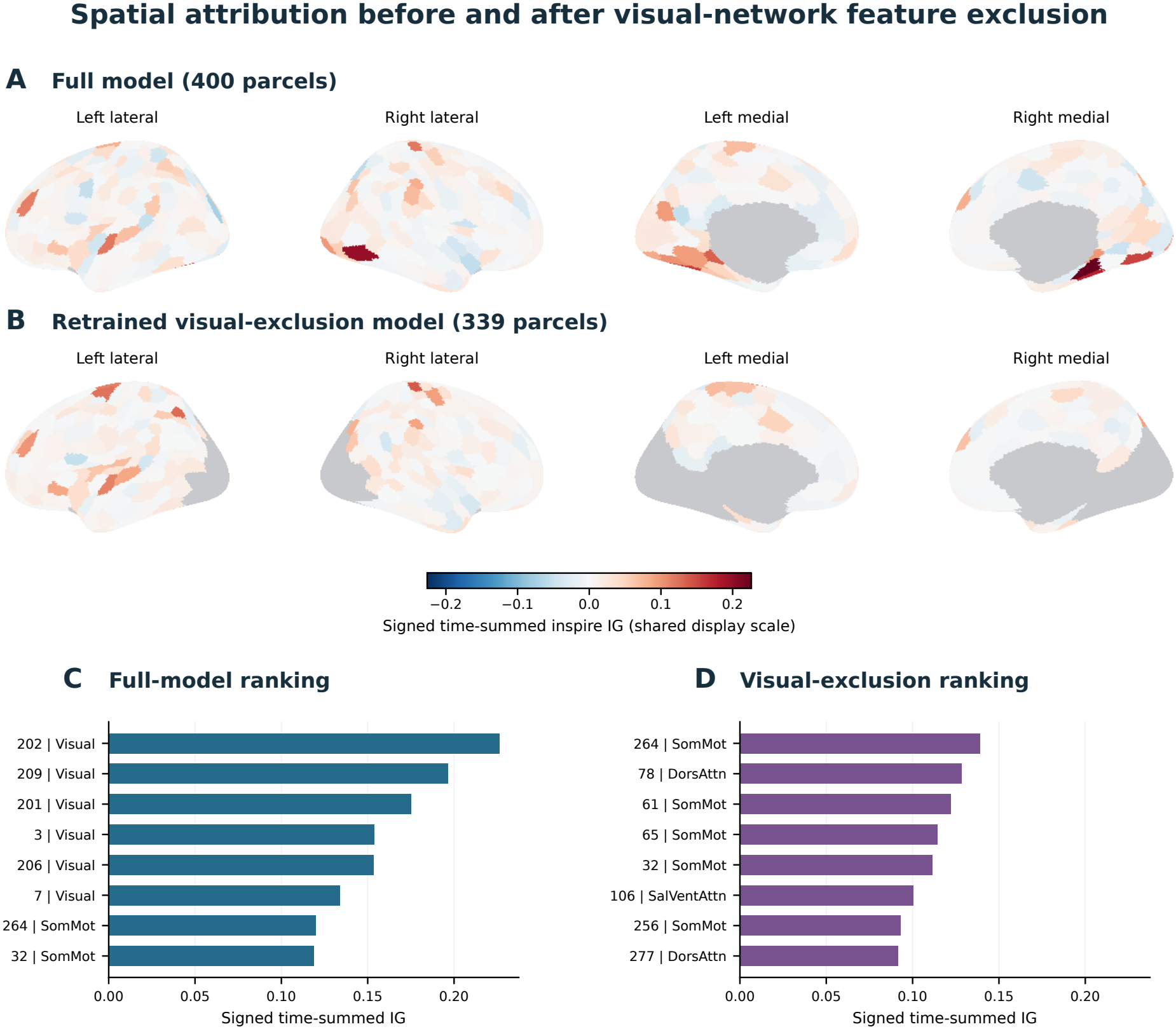
Spatial attribution before and after visual-network feature exclusion. Both models explain the same 317 *inspire* windows correctly classified by both participant-held-out models, contributed by 15 participants. Signed integrated gradients of the target class logit were computed relative to an all-zero reference, averaged within participants and then equally across participants, and summed over the ten input positions. (A) Full model using 400 parcels. (B) Model retrained after excluding the 61 visual-network parcels, using 339 retained parcels. Red and blue indicate positive and negative contributions, respectively, with a shared symmetric display scale across cortical views. Gray indicates the medial wall and, in (B), the excluded parcels. (C,D) The eight highest-ranking parcels according to their signed, time-summed group attributions for the full and reduced-input models, respectively. Parcel identifiers and functional-network assignments are indicated. Attribution magnitudes are expressed in the respective models’ class-logit units.

When rankings were restricted to the 339 parcels shared by both models, somatomotor parcel 264 ranked first in both models. Dorsal attention parcel 78 and somatomotor parcel 61 increased in rank from 18 and 23 to 2 and 3, respectively. These comparisons characterize differences in the relative spatial contributions supporting predictions after model retraining (Table S10).

We additionally examined the sensitivity of the spatial attribution maps to the choice of reference input. Alternative run-start references altered attribution magnitudes while preserving broad similarities in the spatial distribution of contributions. Cosine similarity between signed group-level maps ranged from 0.852 to 0.975 across reference pairs (Appendix I.3).

Together, these analyses illustrate how spatial feature attribution, targeted feature exclusion, and model retraining can be combined to characterize the predictive information available across different sets of neural inputs.

### 3.5 Temporal attribution across label alignments

In addition to identifying spatial contributions to decoder predictions, we examined how predictive contributions were distributed across the temporal input window. Signed IG values were summed across parcels at each input position to obtain temporal attribution profiles for the two label alignments (Figure 7).

**Figure 7:**
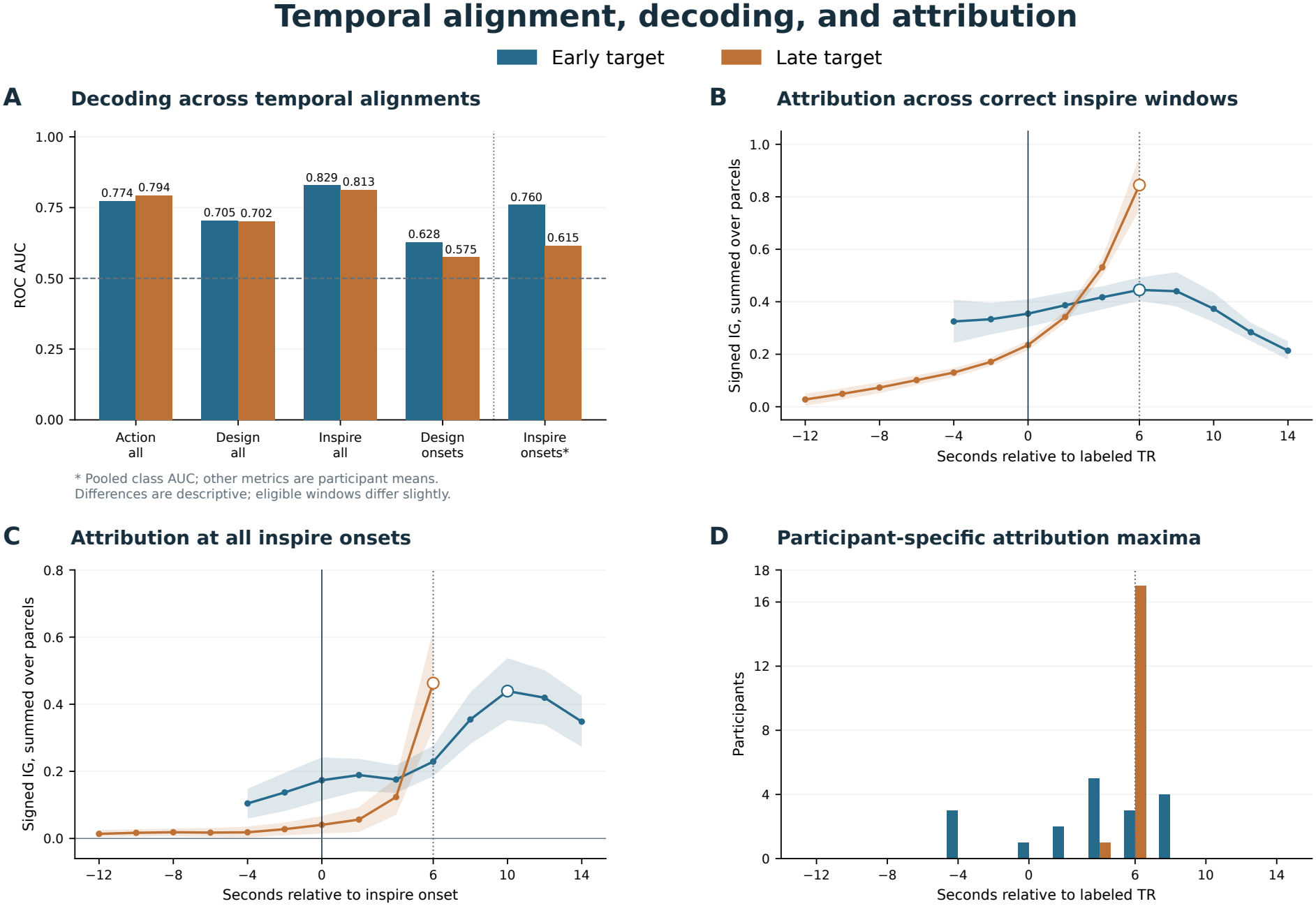
Temporal attribution profiles under alternative label alignments. (A) AUC for early-target and late-target alignments: macro AUC for the action and design models on all windows, *inspire* AUC on all windows, and AUC at design-state transitions and at transitions into *inspire*. (B) Mean signed integrated gradients over time for correctly predicted inspire windows (early target: 540 windows, 18 participants; late target: 531 windows, 18 participants). (C) Corresponding attribution profiles for all *inspire* onsets, regardless of correct prediction. (D) Distribution of participant-specific attribution maxima, calculated using the correct inspire cohort from (B). Signed attributions were averaged across eligible windows within participants, summed across parcels at each input position, and averaged equally across participants without amplitude normalization. Shading indicates pointwise 95% participant-level bootstrap intervals. Temporal values are expressed in class-logit attribution units.

For correctly classified *inspire* windows, the early-target model exhibited a broad maximum in mean signed attribution around the sixth and seventh input positions, followed by a decline toward the end of the window. In contrast, the late-target model exhibited increasing attribution across the input sequence, with its maximum at the final input position.

When expressed relative to the target annotation, the maximum group-level signed attribution occurred at +6 s under both alignments. However, this time point corresponded to an intermediate input position in the early-target model and the final available observation in the late-target model. The early-target alignment therefore captured both the increase and subsequent decline in temporal attribution, whereas the late-target alignment did not include observations beyond this maximum.

Participant-level attribution maxima also differed between the two alignments. Under the early-target alignment, individual maxima ranged from −4 to +8 s, with 12 of 18 participants exhibiting maxima between +4 and +8 s. Under the late-target alignment, 17 of 18 participants exhibited their maximum attribution at the final input position (+6 s), with the remaining participant exhibiting a maximum at +4 s.

To examine sensitivity to annotation boundaries, we repeated the temporal attribution analysis using windows corresponding to transitions into *inspire* (Figure S3). For correctly classified transition onsets, the group-level attribution maximum occurred at +10 s under the early-target alignment and +6 s under the late-target alignment. The same maximum locations were observed when all eligible *inspire* onsets were included, regardless of classification outcome.

These results demonstrate that temporal attribution profiles depend on both the temporal coverage of the input window and the selection of annotated events. Although the all-window attribution maxima are consistent with the adopted hemodynamic lag, the dependence on window boundaries and annotation onsets precludes a direct physiological interpretation of these maxima.

## 4 Discussion

In this study, we developed and evaluated a computational framework for interpretable cross-participant decoding of continuously annotated fMRI data, using creative problem solving as a naturalistic experimental testbed. Building on the experimental paradigm introduced in our previous NeuroDesign chapter [3], we examined two complementary annotation streams derived from observable behavior and retrospective reports of the design process. Our findings demonstrate that both types of annotations can be decoded from brain activity in previously unseen participants. More broadly, the study illustrates how temporal modeling, participant-held-out evaluation, structured statistical controls, and feature attribution can be combined to address methodological challenges in continuous neural decoding.

### 4.1 Cross-participant decoding of continuous behavior

Naturalistic experimental paradigms provide opportunities to investigate cognitive processes beyond the constraints of conventional experimental designs [20]. Previous computational studies have demonstrated the feasibility of identifying cognitive stages during problem solving [2], uncovering latent neural states during design ideation [12], and reconstructing continuous semantic information from fMRI [25]. Our findings complement these approaches by demonstrating cross-participant decodability of time-resolved annotations during self-directed behavior, where the sequence and duration of activities are not externally prescribed. The availability of both observable action and retrospectively reported design-state annotations provides complementary targets for evaluating continuous neural decoders.

Despite substantial variability in the frequency and temporal organization of annotated activities, the models achieved above-chance discrimination for both annotation streams. Structured temporal surrogate analyses using separately fitted, fixed-configuration models provided complementary statistical evidence, with all six action classes and 12 of the 15 design-state classes reaching significance after within-task multiple-comparison correction.

The ability to decode these annotations in unseen participants suggests that some predictive information is shared across individuals, despite differences in how they approach the design problems. Importantly, participant-level partitioning prevents overlapping or temporally adjacent windows from the same participant from entering both training and evaluation sets. Such considerations are particularly relevant when extending supervised learning to continuous neuroimaging datasets, where large numbers of temporally dependent observations may obscure the relatively small number of independent participants [26, 27].

### 4.2 Discrimination versus multiclass recognition

Our results highlight the importance of distinguishing class-specific discrimination from reliable multiclass recognition. For example, *inspire* accounted for only 4.2% of the design-state windows but achieved the highest observed mean participant-level AUC, with precision approximately 6.7 times its prevalence. Nevertheless, both precision and recall remained modest. Similarly, *identify* achieved relatively high AUC without any correct multiclass predictions under the argmax decision rule.

These findings illustrate why a single performance metric may provide an incomplete characterization of continuous neural decoders. In naturalistic experimental settings, where class frequencies emerge from participants’ behavior rather than being experimentally controlled, discrimination and decision-level metrics provide complementary information about model capabilities [22].

Recurrent neural networks have previously been used to exploit temporal dependencies in fMRI decoding, including the classification of fine-grained task states [17, 29]. Our findings complement these studies by evaluating recurrent modeling during continuously annotated, self-directed behavior. Although the GRU yielded higher macro and *inspire* AUC point estimates than the matched linear decoders, the multi-TR linear decoder achieved higher mean participant-level balanced accuracy. Furthermore, both linear models selected the strongest regularization available in the tested grid. The present comparisons therefore do not establish the general superiority of recurrent architectures, but demonstrate the feasibility of decoding continuous design activity using both linear and nonlinear models. These findings emphasize the importance of evaluating architectural choices against matched baselines and multiple performance metrics.

### 4.3 Temporal alignment and decoding at state transitions

An important methodological consideration in continuous fMRI decoding is the temporal alignment between behavioral annotations and the measured BOLD signal. The delayed and variable hemodynamic response complicates the correspondence between the timing of cognitive processes and their associated BOLD measurements [11]. Unlike discrete experimental trials, continuously annotated states can have variable durations and may occur in rapid succession. Consequently, the temporal context available to a decoder may include neural activity associated with both the target state and neighboring states.

Previous work has demonstrated the utility of time-domain fMRI decoding when experimental events occur in close temporal proximity [18]. Computational analyses of naturalistic neuroimaging have also highlighted the organization of continuous experience into relatively stable neural activity patterns separated by event boundaries [4]. Whereas these approaches model temporally evolving neural responses or identify latent event structure, our analysis examines how temporal alignment influences supervised decoding at independently annotated behavioral and design-state boundaries.

Although the two temporal alignments yielded similar overall design-state discrimination, differences were more pronounced when decoding at annotated state transitions. In particular, the alignment providing greater post-annotation coverage yielded higher transition-onset AUC point estimates, both across design states and for transitions into *inspire*.

One possible explanation is that, at state transitions, BOLD observations preceding the target annotation may contain substantial information associated with the preceding state, whereas observations following the annotation may better capture the delayed hemodynamic response associated with the newly entered state. For sustained states, the precise placement of the input window may be less consequential. However, the present analyses do not directly establish this mechanism.

These findings suggest that evaluating performance across all time points may obscure differences in a model’s ability to decode changes in ongoing activity. Evaluating continuous neural decoders specifically at annotated state boundaries may therefore provide a complementary assessment of model performance.

This consideration is potentially relevant to other naturalistic neuroimaging paradigms involving continuously evolving cognitive or behavioral processes. However, the two alignments were evaluated using the same underlying recordings and slightly different sets of eligible windows. These descriptive comparisons therefore motivate further investigation rather than establishing an optimal temporal alignment.

### 4.4 Interpreting spatial and temporal decoder contributions

Interpreting predictive neuroimaging models requires distinguishing predictive performance, feature-level contributions, and their underlying biological meaning [13, 14]. Our analyses primarily address predictive performance and feature-level interpretation through participant-held-out evaluation and spatiotemporal feature attribution. Using inspiration-seeking (*inspire*) as an exploratory case study, we illustrate how signed integrated gradients, reference sensitivity, and targeted feature exclusion can provide complementary information about the behavior of a nonlinear temporal decoder.

The full-model attribution maps revealed prominent visual-network contributions alongside contributions from attention and somatomotor networks. Given the nature of the design task and the definition of *inspire* as returning to the problem for inspiration, these patterns may reflect visual inspection, tablet interactions, and other processes accompanying the annotated activity.

Retraining after excluding visual-network parcels demonstrated that predictive information remained available in the retained parcel representation. The corresponding attribution maps highlighted somatomotor and dorsal attention parcels. This analysis illustrates how feature attribution can be combined with targeted input exclusion and model retraining to investigate the distribution of predictive information across different sets of neural inputs. However, the persistence of decoding performance does not establish independence from visual processing, since visual information may also be represented in other functional networks.

Temporal attribution provided a complementary view of model behavior. Both alignments exhibited their maximum group-level signed attribution at six seconds after the target annotation when considering all correctly classified *inspire* windows. However, this maximum occurred at the final available observation under the late-target alignment, whereas the early-target alignment captured a subsequent decline.

Furthermore, restricting the analysis to transitions into *inspire* shifted the attribution maximum of the early-target model to ten seconds after the annotation. Together, these observations illustrate the sensitivity of temporal attribution profiles to input window coverage and the selection of annotated events. Although some findings are consistent with the expected hemodynamic delay, the observed attribution profiles may also reflect state duration, neighboring activities, differences in the evaluated cohorts, and the recurrent architecture’s sensitivity to recent observations. They should therefore not be interpreted as direct estimates of the hemodynamic response.

The reference sensitivity analysis additionally illustrates that integrated gradients depend on the contrast used to explain model predictions [24]. Although alternative reference inputs preserved broad similarities in the spatial attribution maps, they also changed attribution magnitudes. Explicit consideration of reference inputs, temporal alignment, and feature aggregation is therefore important when interpreting nonlinear decoders of continuous fMRI data. These considerations are consistent with broader efforts to improve the interpretability and neuroscientific validity of predictive neuroimaging models [13].

### 4.5 Limitations

Several limitations should be considered. First, the independent sample comprised 19 participants. Although overlapping windows provide dense temporal coverage, they do not increase the number of independent participants or behavioral episodes. Small sample sizes can lead to substantial uncertainty in cross-validated neuroimaging prediction estimates [26]. The participant-held-out evaluation assesses generalization within the present experimental setting, but generalization to independent cohorts and other naturalistic paradigms remains to be established.

The bootstrap intervals were computed by resampling participants while treating the saved held-out predictions as fixed. They therefore do not account for variability arising from model retraining. Furthermore, any two outer models share 17 of their 18 development participants, introducing dependencies between participant-level performance estimates [6]. The reported intervals should consequently be interpreted as descriptive rather than as a complete characterization of generalization uncertainty.

Second, design-state annotations depend on retrospective recall, interview prompts, coding decisions, and temporal alignment. Observable actions and reported design states may also share substantial information. For example, inspiration-seeking and reading the problem instructions may involve similar observable behavior. The present analyses do not establish whether design-state decoding captures information beyond that available from observable actions. Future work could explicitly examine the relationship between the two annotation streams and evaluate decoding within matched behavioral contexts.

Third, the present framework performs offline decoding. Normalization uses complete run time series, and input windows include BOLD observations following the target annotations. Consequently, the reported performance should not be interpreted as evidence of prospective or real-time decoding capabilities.

Fourth, the attribution analyses primarily characterize correctly classified *inspire* windows. These maps describe contributions to a particular model output relative to a specified reference, rather than statistically established neural activation patterns or class-specific neural mechanisms. Successful decoding does not necessarily establish the neural processes underlying the decoded information [14, 21]. Visual input, motor behavior, gaze, and residual acquisition artifacts may contribute to the observed decoding and attribution patterns. Furthermore, attribution magnitudes across separately trained models depend on their respective logit scales. Additional experimental controls and attribution validation would be necessary to establish stronger physiological or mechanistic interpretations [1, 13].

Finally, the temporal surrogate analyses characterize a separately fitted fixed-configuration pipeline rather than the original nested hyperparameter-search pipeline. Their interpretation depends on the assumptions underlying circular shifts within retained window sequences, including temporal stationarity and boundary effects. These analyses provide complementary statistical evidence under the specified surrogate procedure rather than excluding all possible sources of confounding.

## 5 Conclusion

We present a computational framework for interpretable cross-participant decoding of continuously annotated fMRI data. Using continuous creative problem solving as an experimental testbed, we demonstrate the feasibility of decoding observable actions and retrospectively reported design states in previously unseen participants. Our findings highlight the importance of participant-level evaluation, complementary performance metrics, and temporal alignment, particularly when decoding transitions between annotated states. We further illustrate how spatial and temporal feature attribution can be combined with targeted feature exclusion and model retraining to characterize decoder behavior. Together, these analyses provide a methodological foundation for developing and evaluating neural decoders in continuous, naturalistic experimental settings.

## Author contributions

J.A. and M.S. conceptualized the original study, designed the experimental paradigm, and collected the data. J.A. and A.B. developed the annotation framework and coding schemes for the action and design-state labels. A.B. contributed to data acquisition, preprocessing, and initial data annotation. C.V. conceptualized and developed the computational analyses, implemented the decoding and attribution framework, performed the analyses, generated the figures, and wrote the initial draft of the manuscript. Y.L. contributed to methodological development and assisted with the computational analyses. M.S. contributed to funding acquisition, supervised the research, guided the methodological direction and interpretation of the results, and revised the manuscript. All authors contributed to reviewing and editing the manuscript.

## Acknowledgments and funding

This work was supported by the Hasso-Plattner Design Thinking Research Program (HPDTRP) grant to M.S.

## Data and Code Availability

Raw neuroimaging and behavioral recordings are not publicly available. Derived data supporting the findings of this study are available from the corresponding author upon reasonable request, subject to applicable institutional and data-sharing requirements.

The code used for the computational analyses, model training, evaluation, and feature attribution will be made publicly available through the Brain Dynamics Lab GitHub repository upon publication.

## A Task instruction pages

Each design challenge had an instruction page that stated the problem and the task. Participants could return to this page during a run with the view problem button on the tablet interface (Table S11). Time spent looking at the page is coded as the action *view problem*, and as the design state *read* when the participant reads or rereads the instructions. Figure S1 shows the three example problems. Example images, which provided context, were also shown for each of the three problems.

**Figure S1:**
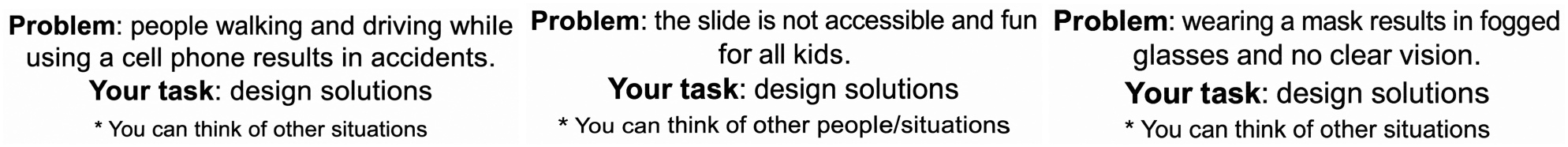
Instruction pages for the three design challenges. Each page states the problem, the request to design solutions, and image examples. Image examples were scrubbed from this version. All three tasks, *car*, *mask*, and *slide* are shown here.

## B Complete design-class results

The full statistics describing the five highest AUC design-state classes can be found in Supplementary Table S1. These statistics show the precision, recall, and F1 in more detail.

The main per-class plot displays classes accounting for at least 1% of retained windows and represented in at least ten participants in the primary analysis. This post hoc display rule depends on support, and the extended timing plot uses the same displayed classes. Supplementary Table S2 preserves the complete 15-state vocabulary and reports the low support classes omitted from that plot. All classes remain in model fitting, pooled metrics, and each participant’s macro AUC when evaluable. Window counts should not be interpreted as independent annotation events.

**Table S1:** Five highest AUC design classes in the primary analysis. AUCs are mean subject values with 95% participant bootstrap intervals. Support counts windows; *S* counts evaluable participants. Precision (*P*), recall (*R*) and F1 are pooled.

| Class | AUC [95% interval] | Support | *S* | *P* | *R* | F1 |
|---|---|---|---|---|---|---|
| inspire | 0.829 [0.763, 0.889] | 1,225 | 19 | 0.282 | 0.441 | 0.344 |
| read | 0.824 [0.776, 0.869] | 729 | 19 | 0.211 | 0.209 | 0.210 |
| identify | 0.756 [0.685, 0.821] | 386 | 19 | 0.000 | 0.000 | 0.000 |
| label | 0.740 [0.696, 0.776] | 10,715 | 19 | 0.531 | 0.627 | 0.575 |
| review | 0.730 [0.631, 0.813] | 748 | 15 | 0.141 | 0.057 | 0.082 |

**Table S2:** Complete design class support and discrimination. *S* is the number of participants with evaluable one-versus-rest AUC, and AUC is their unweighted mean. Asterisks identify classes omitted from Figure 4A by the prevalence/coverage rule.

|  | Primary: early-target |  |  | Extended: late-target |  |  |
| Class | Windows | *S* | AUC | Windows | *S* | AUC |
|---|---|---|---|---|---|---|
| read | 729 | 19 | 0.824 | 502 | 18 | 0.861 |
| label | 10,715 | 19 | 0.740 | 10,836 | 19 | 0.752 |
| sketch | 7,897 | 19 | 0.725 | 7,976 | 19 | 0.733 |
| start | 454 | 16 | 0.715 | 443 | 16 | 0.644 |
| search | 1,656 | 19 | 0.716 | 1,654 | 19 | 0.688 |
| stop * | 218 | 16 | 0.699 | 224 | 16 | 0.707 |
| commit | 1,481 | 19 | 0.719 | 1,473 | 19 | 0.717 |
| develop | 1,956 | 19 | 0.556 | 1,969 | 19 | 0.545 |
| identify | 386 | 19 | 0.756 | 390 | 19 | 0.747 |
| review | 748 | 15 | 0.730 | 734 | 15 | 0.757 |
| inspire | 1,225 | 19 | 0.829 | 1,218 | 19 | 0.813 |
| stuck | 1,320 | 17 | 0.652 | 1,354 | 17 | 0.671 |
| reflect * | 181 | 14 | 0.515 | 190 | 14 | 0.481 |
| tablet * | 130 | 10 | 0.631 | 130 | 10 | 0.678 |
| recall * | 65 | 8 | 0.613 | 65 | 8 | 0.620 |

## C Linear baseline comparison

Supplementary Table S3 shows the full Macro AUC and Inspire AUC comparison between the single-TR linear model, multi-TR linear model, and the GRU model. Multi-TR minus single-TR macro AUC was *−*0.0016 (descriptive paired participant 95% interval: [*−*0.0154, 0.0108]).

**Table S3:** Matched early-target design decoders. All values are mean subject AUCs over the same 19 outer participants.

| Decoder | Macro AUC | Inspire AUC |
|---|---|---|
| Single-TR linear | 0.667 | 0.783 |
| Multi-TR linear | 0.666 | 0.796 |
| GRU | 0.705 | 0.829 |

## D Extended analysis of temporal label alignment

The primary early-target alignment targets the annotation at window start +2 TRs and was chosen to provide some pre-label context and more extensive post-label context. The alternative late-target alignment targets window start +6 TRs. At a TR of 2 s, its ten observation times range from −12 to +6 s relative to the labeled TR, placing the three-TR lagged anchor at the final input position. The two settings use the same window length, parcel representation, architecture and nested subject grouped evaluation scheme, with hyperparameters selected separately within each model’s development folds.

**Table S4:** Primary and alternative alignment subject held-out performance. The early-target is the primary +2-TR target alignment. The late-target is the extended +6-TR alignment. Macro AUC is the equal-subject mean, with 95% participant bootstrap intervals. Accuracy and balanced accuracy are pooled percentages, and F1 is pooled macro F1. All rows use original nested-search held-out models.

| Task | Alignment | Windows | Macro AUC [95% interval] | Acc. | Bal. acc. | F1 |
|---|---|---|---|---|---|---|
| Action | early-target | 28,578 | 0.774 [0.723, 0.814] | 50.64 | 38.60 | 0.388 |
| Action | late-target | 28,785 | 0.794 [0.743, 0.834] | 52.69 | 41.73 | 0.430 |
| Design | early-target | 29,161 | 0.705 [0.667, 0.736] | 41.99 | 15.49 | 0.146 |
| Design | late-target | 29,158 | 0.702 [0.662, 0.734] | 43.50 | 14.57 | 0.138 |

**Table S5:**
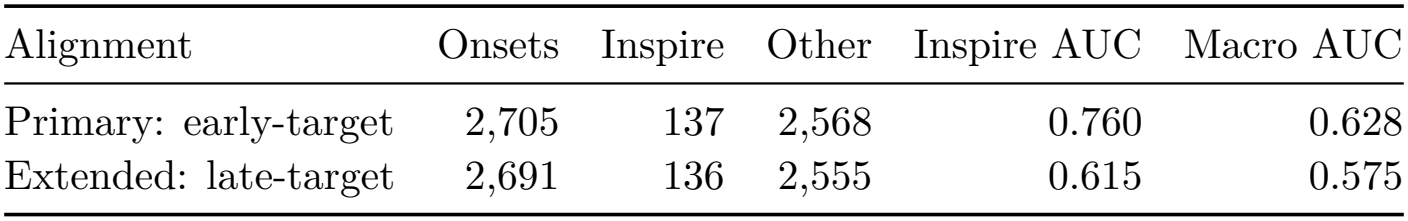
Secondary design-state transition-onset analysis. All examples are annotation onsets regardless of prediction correctness. The inspire AUC pools onset scores across held-out participants; macro AUC first averages evaluable classes within participants, then weights the 19 participants equally.

### D.1 All-window performance and class coverage

The alternative alignment retained 28,785 action windows and 29,158 design windows from the same 19 participants (Table S4). Mean subject macro AUC was 0.794 for action and 0.702 for design. Alternative alignment inspire AUC was 0.813, compared with 0.829 in the primary analysis. Inspire precision, recall and F1 were 0.281, 0.436 and 0.342, respectively. The alternative cohort contained 1,218 inspire windows; 531 were correctly predicted across 18 participants.

Both alignments yielded the same five highest AUC design classes, with different ordering (Figure S2; Table S2). Their shared participants and overlapping recordings make this a within cohort sensitivity analysis. Complete support and AUC values for all 15 states remain in Table S2.

### D.2 State-transition onsets

The transition analysis selects the first target TR of a new annotation block, with a known and different preceding state in the same participant and run. It includes both correct and incorrect predictions. Run onsets with unknown predecessors were excluded, and both positive and negative examples were restricted to transition onsets. The extended analysis compares the two alignments using their respective onset cohorts. For the design models, the primary and alternative alignments retained 2,705 and 2,691 onsets, respectively, from all 19 participants. Mean subject macro AUC across evaluable classes was 0.628 for the primary alignment and 0.575 for the alternative alignment (Table S5).

Pooled inspire one-versus-rest AUC at these onsets was 0.760 for early-target and 0.615 for late-target. Positive examples were 137 and 136 inspire onsets, respectively, and negatives were 2,568 and 2,555 other-state onsets. These pooled class AUCs compare probabilities across outer models and are distinct from mean subject class AUCs on all windows. The cohorts share participants but are not identical sets of onsets.

**Figure S2:**
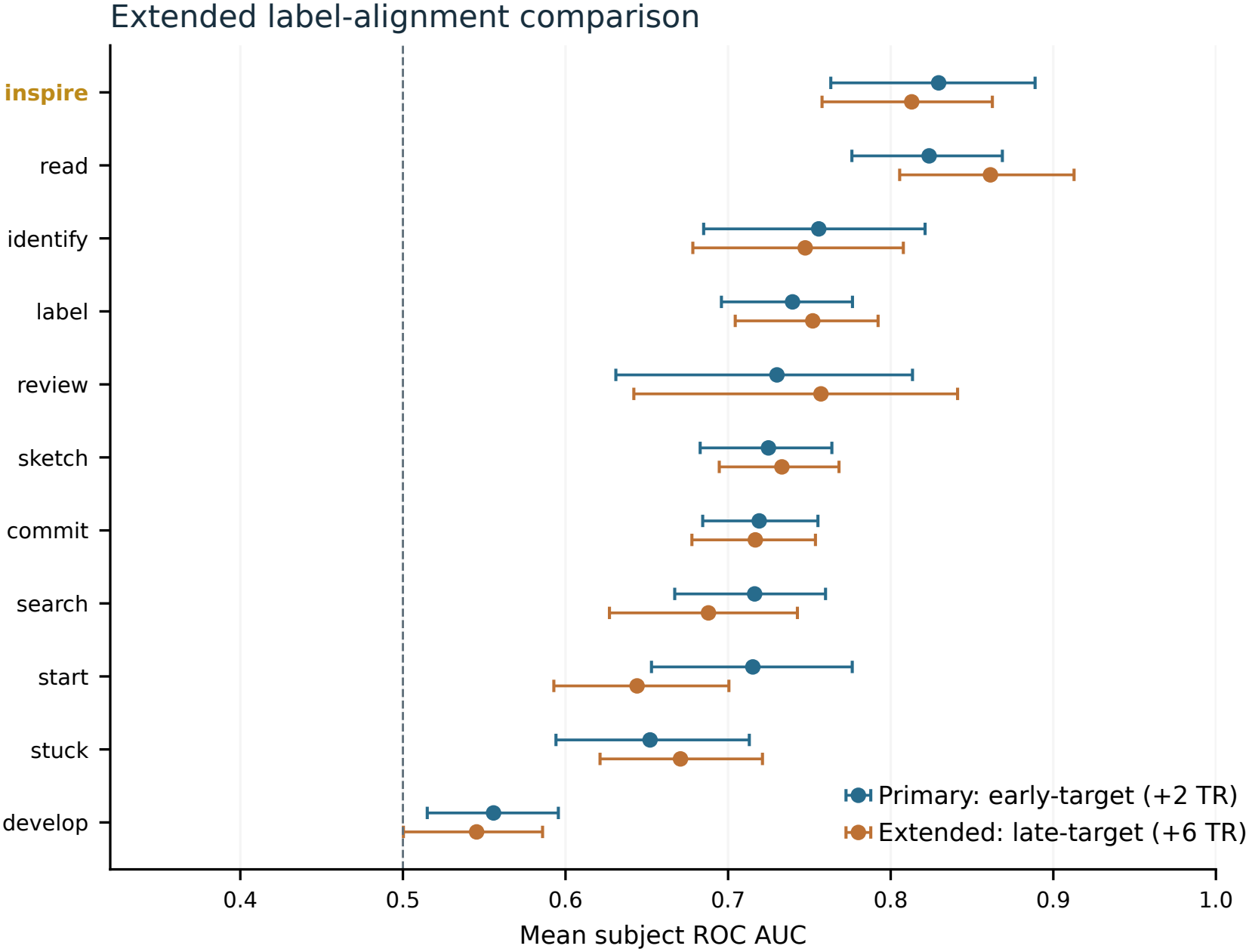
Extended comparison of label alignments. Mean subject design-class AUC with descriptive 95% participant bootstrap intervals. The primary early-target condition uses target offset +2 TRs; the alternative late-target condition uses +6 TRs. The displayed classes and ordering match Figure 4A, based on primary-analysis support and AUC, respectively. All 15 classes are reported in Table S2. The dashed AUC 0.5 line is a reference, not a temporal null test. Both conditions use the same participants and overlapping recordings, with different retained examples.

## E Signed temporal attribution at transitions into inspire

This analysis applies the signed temporal summary from Figure 7 to windows whose target TR marks a transition into inspire. A transition requires a known, different preceding annotation within the same participant and run. Each model retains its own eligible windows and participants; no matching or intersection is imposed. We use original subject held-out, true-inspire logit IG with the zero reference. Signed maps are averaged within participants, summed over the 400 parcels at each input time, and then averaged equally across contributing participants.

The primary transition panel retains onsets correctly predicted by the respective held-out model: 61 onsets from 17 participants under early-target and 27 onsets from 11 participants under late-target. This preserves the correctness rule and signed aggregation used in the main figure while restricting eligibility to annotated onsets. The mean signed profile peaks at +10 s under early-target and +6 s under late-target; the latter window ends at that time. The later early-target observations show a subsequent decline. These onset specific results differ from the +6-s group peak in the complete correct inspire cohorts.

A separately labeled panel includes all inspire onsets, regardless of correctness: 137 windows/19 participants under early-target and 136 windows/19 participants under late-target. The peak locations remain +10 s and +6 s, respectively (Table S6). Shaded intervals are 95% participant bootstrap intervals. The figure describes model contributions at annotation transitions.

**Table S6:** Signed inspire transition summaries. Each alignment retains its own eligible windows. Correct means correctly predicted by that alignment’s held-out model. Profiles use the signed, unnormalized aggregation from Figure 7. Peak positions are one-based input indices; peak times are seconds relative to the annotated transition into inspire.

| Alignment | Cohort | Onsets | Subjects | Peak position | Peak time (s) |
|---|---|---|---|---|---|
| early-target | Correct | 61 | 17 | 8 | +10 |
| early-target | All outcomes | 137 | 19 | 8 | +10 |
| late-target | Correct | 27 | 11 | 10 | +6 |
| late-target | All outcomes | 136 | 19 | 10 | +6 |

**Figure S3:**
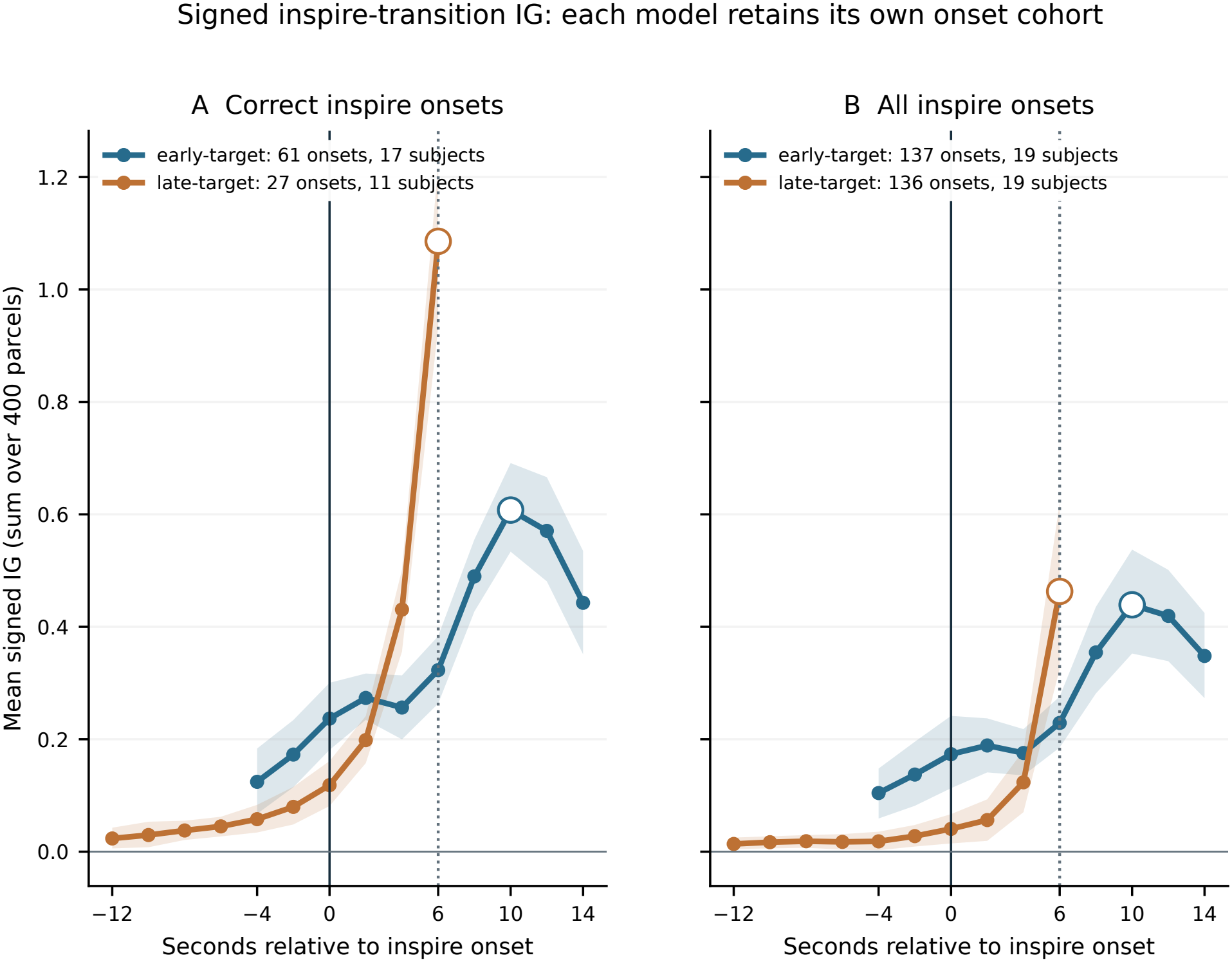
Signed temporal IG for transitions into inspire. Each model retains its own eligible onset cohort. (A) Correctly predicted inspire onsets: early-target, 61 windows/17 participants; late-target, 27 windows/11 participants. (B) All inspire onsets, including incorrect predictions: early-target, 137 windows/19 participants; late-target, 136 windows/19 participants. The signed, unnormalized aggregation matches Figure 7. Both panels share a vertical scale in class-logit attribution units. Shading shows 95% participant bootstrap intervals. Solid and dotted vertical lines mark the annotated onset and six-second lag reference; outlined points mark group maxima.

## F Complete primary-model class and participant AUCs

Figures S4 and S5 show complete per-class and per-participant AUCs for the early-target design and action models. Class AUC is the equal participant mean of one-versus-rest AUCs among evaluable participants. Participant macro AUC averages that participant’s classes with both positive and negative examples, an unavailable class is not assigned zero. All 15 design and six action classes are retained here, with low-support states marked explicitly.

**Figure S4:**
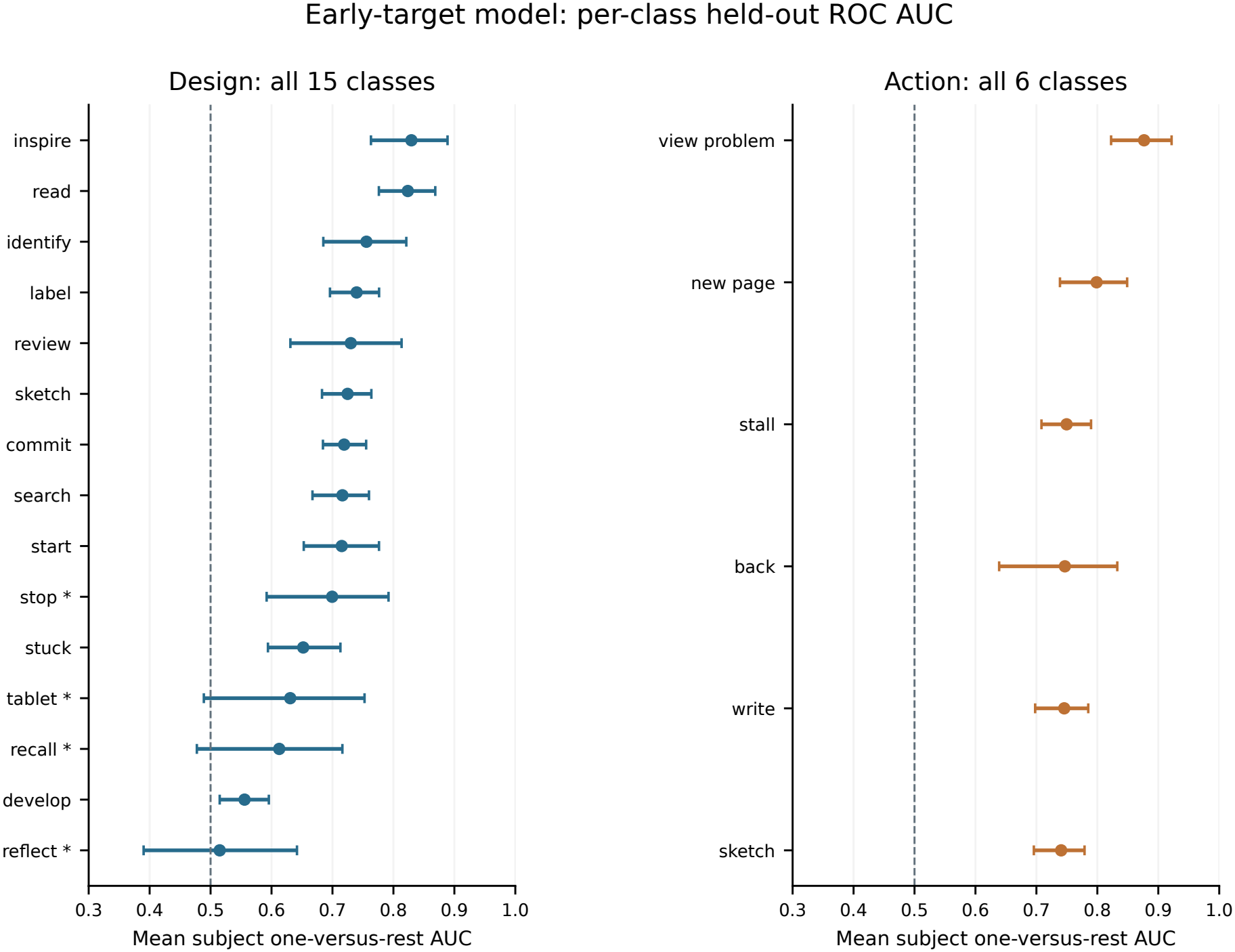
Per-class AUC for the primary design and action models. Both models use early-target alignment. Points show mean participant one-versus-rest AUC. Intervals are descriptive 95% participant bootstrap intervals. All classes are shown. Asterisks mark classes below 1% of windows or represented in fewer than ten participants. The dashed line marks 0.5 AUC.

**Figure S5:**
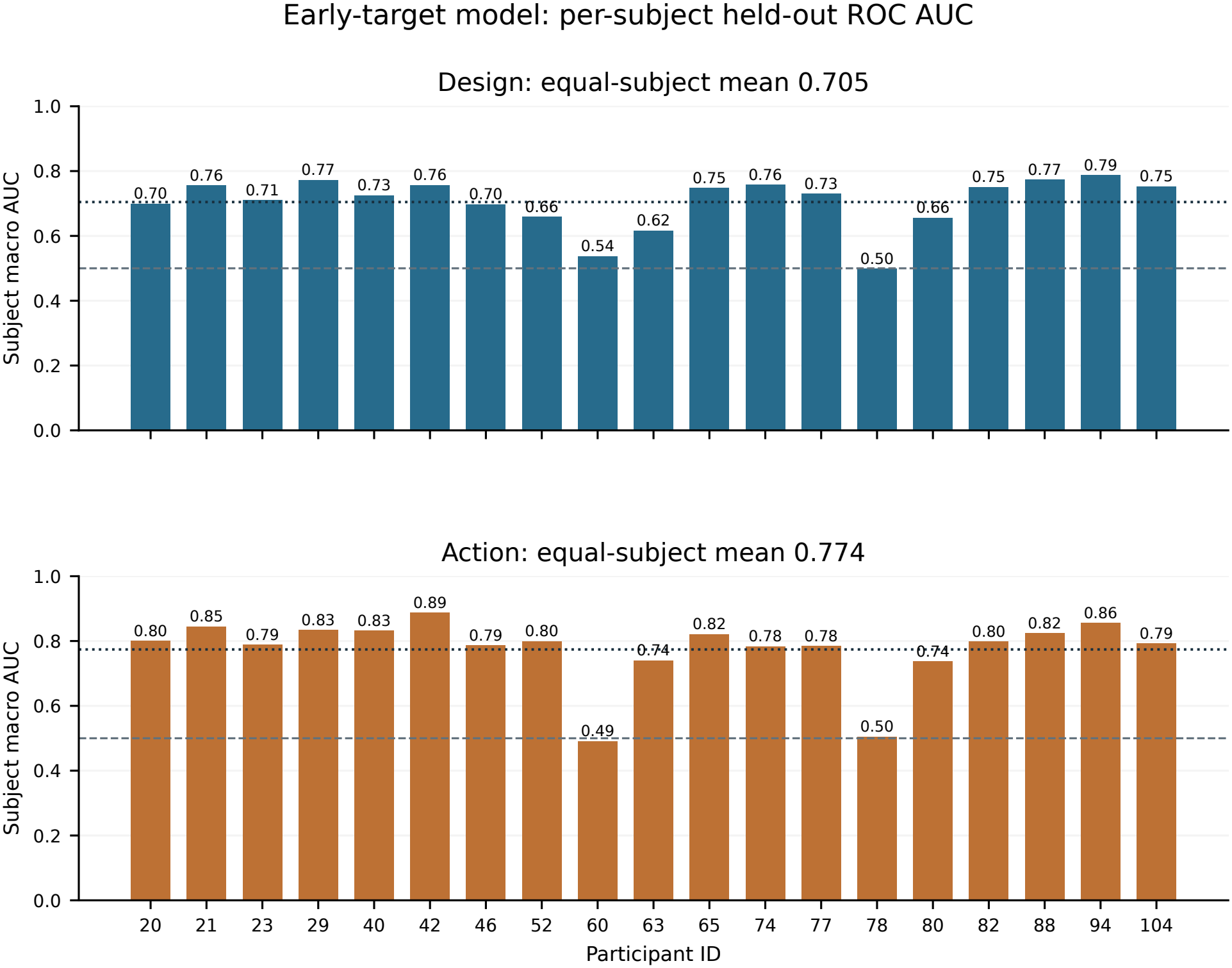
Per-participant macro AUC for the primary design and action models. Each bar represents one participant’s held-out predictions. Macro AUC averages evaluable classes within that participant. Dotted lines show the equal participant means: design 0.705 and action 0.774. Dashed lines mark AUC 0.5 as a reference.

## G Fixed configuration null distributions and class results

Figure 5 displays the 199 action and 300 design surrogate evaluations alongside their unshifted fixed-model statistics. All evaluations use 19 held-out participants.

### Implementation details

Due to computational constraints, a fixed configuration was set. The fixed configuration used a peak learning rate of 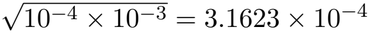 and AdamW weight decay of 0.01, the geometric midpoints of the original search intervals, with the 2,400-step training recipe. These settings were not retuned against the new observed or surrogate scores. Within a run, retained windows were ordered by their original start coordinates. For retained run length *N*, the circular shift offset was sampled uniformly from the integers in [30, *N* − 30) using label shift seed 42. Offsets therefore refer to retained window positions, not necessarily consecutive original TRs. Class-wise tests used mean participant class AUC.

Table S7 reports mean participant one-versus-rest AUC for all classes. Holm correction uses separate action (6-class) and design (15-class) families, including low-support states. Reference ranges contain the central 95% of surrogate scores and are not confidence intervals for observed AUC. All six action classes pass the 0.05 threshold, with adjusted value 0.0300. Twelve design classes pass, each with adjusted value 0.0498; reflect, tablet, and recall have adjusted values 0.2458, 0.1495, and 0.2458. Inspire exceeds all 300 design surrogates, giving raw empirical tail 0.0033.

**Table S7:** Fixed-model class-wise surrogate results. *S* counts evaluable participants, AUC is their mean, and the reference range contains the central 95% of surrogate class scores (199 action, 300 design). Raw empirical tails use the plus one correction, and Holm adjustment is separate within the six action and 15 design classes. All rows refer to the fixed configuration analysis, not the original nested-search models.

| Class | *S* | Fixed AUC | Null mean | Null 95% range | *p*<sub>shift</sub> | Holm |
|---|---|---|---|---|---|---|
| **Action (6-class family)** |  |  |  |  |  |  |
| write | 19 | 0.749 | 0.500 | [0.483, 0.519] | 0.0050 | 0.0300 |
| sketch | 19 | 0.747 | 0.498 | [0.479, 0.519] | 0.0050 | 0.0300 |
| new page | 19 | 0.799 | 0.499 | [0.467, 0.530] | 0.0050 | 0.0300 |
| view problem | 18 | 0.875 | 0.499 | [0.448, 0.552] | 0.0050 | 0.0300 |
| back | 14 | 0.772 | 0.494 | [0.413, 0.573] | 0.0050 | 0.0300 |
| stall | 19 | 0.748 | 0.500 | [0.473, 0.527] | 0.0050 | 0.0300 |
| **Design (15-class family)** |  |  |  |  |  |  |
| read | 19 | 0.827 | 0.497 | [0.449, 0.543] | 0.0033 | 0.0498 |
| label | 19 | 0.745 | 0.500 | [0.481, 0.519] | 0.0033 | 0.0498 |
| sketch | 19 | 0.730 | 0.499 | [0.473, 0.523] | 0.0033 | 0.0498 |
| start | 16 | 0.712 | 0.499 | [0.423, 0.568] | 0.0033 | 0.0498 |
| search | 19 | 0.712 | 0.500 | [0.462, 0.533] | 0.0033 | 0.0498 |
| stop | 16 | 0.685 | 0.495 | [0.397, 0.587] | 0.0033 | 0.0498 |
| commit | 19 | 0.722 | 0.501 | [0.474, 0.528] | 0.0033 | 0.0498 |
| develop | 19 | 0.557 | 0.502 | [0.468, 0.540] | 0.0066 | 0.0498 |
| identify | 19 | 0.753 | 0.500 | [0.430, 0.571] | 0.0033 | 0.0498 |
| review | 15 | 0.723 | 0.498 | [0.434, 0.569] | 0.0033 | 0.0498 |
| inspire | 19 | 0.835 | 0.501 | [0.454, 0.553] | 0.0033 | 0.0498 |
| stuck | 17 | 0.662 | 0.502 | [0.459, 0.547] | 0.0033 | 0.0498 |
| reflect | 14 | 0.541 | 0.499 | [0.381, 0.604] | 0.2326 | 0.2458 |
| tablet | 10 | 0.628 | 0.501 | [0.351, 0.643] | 0.0498 | 0.1495 |
| recall | 8 | 0.602 | 0.506 | [0.356, 0.689] | 0.1229 | 0.2458 |

**Table S8:**
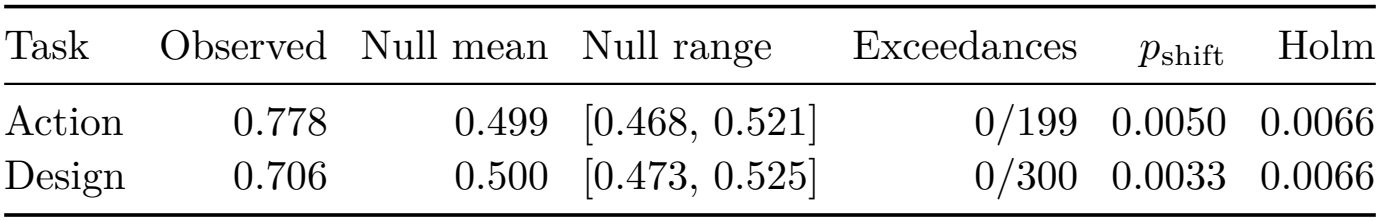
Statistical validation using structured temporal surrogates. Observed AUC represents the mean participant-level macro AUC from separately fitted, unshifted fixed-configuration models under the primary temporal alignment. The null range spans all surrogate scores (199 for action decoding and 300 for design-state decoding). Exceedances indicate the number of surrogate scores greater than or equal to the observed AUC. Holm correction was applied across the two decoding tasks.

| Task | Observed | Null mean | Null range | Exceedances | *p*<sub>shift</sub> | Holm |
|---|---|---|---|---|---|---|
| Action | 0.778 | 0.499 | [0.468, 0.521] | 0/199 | 0.0050 | 0.0066 |
| Design | 0.706 | 0.500 | [0.473, 0.525] | 0/300 | 0.0033 | 0.0066 |

## H Implementation and computational reproducibility

### H.1 Model implementation and evaluation sources

Models were trained with AdamW and class-weighted cross-entropy, with weights proportional to *N*^-1/2^_*c*_ for class counts *N_c_* in the training split. Each fit used batches of 128 windows and 2,400 optimizer steps, and final exponential moving average (EMA) weights with decay 0.99 were retained for evaluation. The learning rate warmed up linearly over the first 5% of steps and then followed a cosine decay, and validation was evaluated every 25 optimizer steps. The parcel projection was a single learned linear layer. Dropout probability 0.5 applied to the output representation of the single-layer GRU. The architecture, class weighting, and candidate selection are described in Section 2. Primary performance estimates and IG use participant held-out outer refits.

### H.2 Evaluation statistics and bootstrap procedures

Intervals are 95% percentile bootstrap intervals from 20,000 participant resamples. Class AUC intervals resampled participants, and pooled decision metric intervals resampled and summed whole-participant confusion matrices. Differences between models used paired participant resamples.

### H.3 Linear baseline settings

The single-TR and multi-TR multinomial logistic models retained the existing per-run normalization without added feature scaling and used training derived class weights with exponent 0.5. The multi-TR model flattened the ten-position window in time major order. L2 regularization was selected independently for each representation from six strengths between 10^−6^ and 10^−1^ using inner subject mean AUC. Fits were optimized to convergence with tolerance 10^−5^ and an increased maximum of 20,000 iterations where needed.

### H.4 IG Completeness

Numerical completeness was assessed against

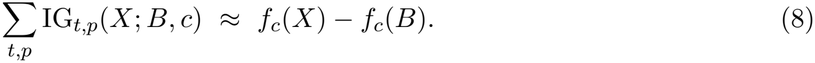

All 462,728 all-zero and run-start reference maps across the four action/design and timing runs passed the completeness check at 64 midpoint integration steps. The maximum normalized discrepancy was 0.0309% of absolute attribution mass. Completeness checks numerical integration relative to the chosen reference.

### H.5 Surface rendering

The maps are drawn on the public fsaverage5 template brain, with each of the 400 Schaefer parcels shown in a single color that reflects its signed attribution. Where a surface triangle straddles two parcels, it was split so that each piece takes one parcel’s color, which avoids blended colors that do not correspond to any value. All views use one color scale centered on zero.

## I Visual network parcel exclusion

### I.1 Complete class-wise decoding comparison

Figure S6 and Table S9 compare the full and visual-network exclusion GRUs on the same 29,161 held-out windows and 19 participants. Class AUC is averaged equally across participants with both positive and negative examples. Intervals are 95% participant bootstrap intervals. Differences are visual-network exclusion model AUC minus full-model AUC.

**Table S9:** Class-wise design AUC after visual-network parcel exclusion. *S* counts evaluable participants. Both GRUs use the same examples and nested evaluation folds. Difference is Excluded minus Full.

| Class | *S* | Full (400) | Excluded (339) | Difference |
|---|---|---|---|---|
| read | 19 | 0.824 | 0.818 | -0.006 |
| label | 19 | 0.740 | 0.710 | -0.030 |
| sketch | 19 | 0.725 | 0.719 | -0.006 |
| start | 16 | 0.715 | 0.649 | -0.066 |
| search | 19 | 0.716 | 0.667 | -0.049 |
| stop | 16 | 0.699 | 0.721 | +0.022 |
| commit | 19 | 0.719 | 0.718 | -0.001 |
| develop | 19 | 0.556 | 0.536 | -0.020 |
| identify | 19 | 0.756 | 0.723 | -0.032 |
| review | 15 | 0.730 | 0.756 | +0.026 |
| inspire | 19 | 0.829 | 0.804 | -0.025 |
| stuck | 17 | 0.652 | 0.646 | -0.006 |
| reflect | 14 | 0.515 | 0.544 | +0.029 |
| tablet | 10 | 0.631 | 0.675 | +0.044 |
| recall | 8 | 0.613 | 0.614 | +0.001 |

**Figure S6:**
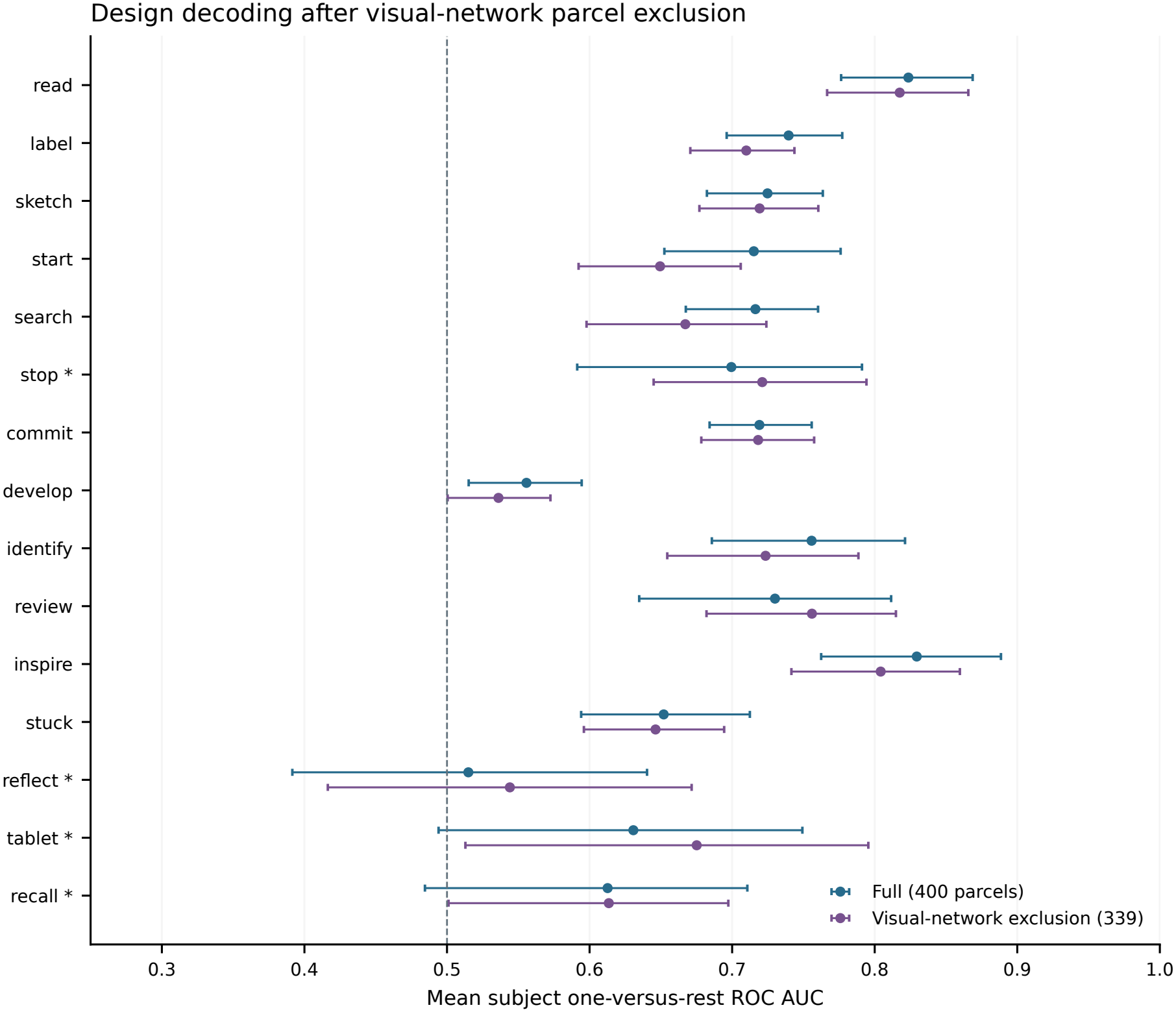
Complete class-wise comparison after visual network parcel exclusion. Points show equal participant mean one-versus-rest AUC for the full and retrained visual-network exclusion models. Bars are 95% participant bootstrap intervals. All 15 classes are retained. Asterisks mark classes below 1% of windows or represented in fewer than ten participants. The dashed line marks AUC 0.5.

### I.2 Matched inspire attribution rankings

Figure 6 and Table S10 use identical inspire windows correct under both held-out models. There are 317 windows from 15 participants, with the same window counts and subject weights in both maps. Signed true-inspire logit IG is averaged within participant, then equally across participants, and summed across the ten input positions. Parcels are ranked by descending signed contribution. Ranks in the two models are not directly comparable as is, because the 61 visual parcels occupy many of the top positions in the full model. Table S10 ranks each model’s ten highest-ranking parcels within its own input feature set: 400 parcels for the full model and 339 for the visual-network exclusion model. Comparisons of rank changes among retained parcels use rankings restricted to the same 339 parcels in both models, so that a change in rank reflects a change in the parcel’s attribution and not just the removal of visual parcels above it.

**Table S10:** Top-ten signed inspire attributions on the matched 317-window cohort. Values are signed time-summed group IG in each model’s logit attribution units. Parcel IDs follow the original 400-parcel ordering. SomMot: somatomotor; DorsAttn: dorsal attention; SalVentAttn: salience/ventral attention.

|  | Full model |  |  | Visual network exclusion |  |  |
| Rank | Parcel | Network | IG | Parcel | Network | IG |
|---|---|---|---|---|---|---|
| 1 | 202 | Visual | 0.226 | 264 | SomMot | 0.139 |
| 2 | 209 | Visual | 0.197 | 78 | DorsAttn | 0.128 |
| 3 | 201 | Visual | 0.175 | 61 | SomMot | 0.122 |
| 4 | 3 | Visual | 0.154 | 65 | SomMot | 0.114 |
| 5 | 206 | Visual | 0.153 | 32 | SomMot | 0.111 |
| 6 | 7 | Visual | 0.134 | 106 | SalVentAttn | 0.100 |
| 7 | 264 | SomMot | 0.120 | 256 | SomMot | 0.093 |
| 8 | 32 | SomMot | 0.119 | 277 | DorsAttn | 0.092 |
| 9 | 106 | SalVentAttn | 0.113 | 276 | DorsAttn | 0.091 |
| 10 | 5 | Visual | 0.103 | 33 | SomMot | 0.087 |

### I.3 Full-model maps and reference sensitivity

Alternative references used each run’s first *n* ∈ {1, 3, 5} supplied TRs. For each parcel, its first-*n* mean in standardized model space was repeated across all ten input positions. Reference comparisons retained identical windows, model weights, and targets. We examined signed-map similarity, parcel rankings, and network summaries.

Run-start references altered attribution magnitudes and some spatial relationships while preserving broad group-map similarity. On identical correct-inspire windows and contributors, cosine similarity between the signed, time-summed 400-parcel group maps was 0.921 for zero versus *n* = 3, 0.852 for zero versus *n* = 5, and 0.975 for *n* = 3 versus *n* = 5. Across all classes, median correct window cosine similarity between *n* = 3 and *n* = 5 was 0.972 for early-target design.

The original full-model cortical characterization and reference comparison are preserved in Figure S7. These maps use all 540 held-out correct-inspire windows from 18 participants under the early-target model, matching the temporal cohort in Figure 7B.

**Figure S7:**
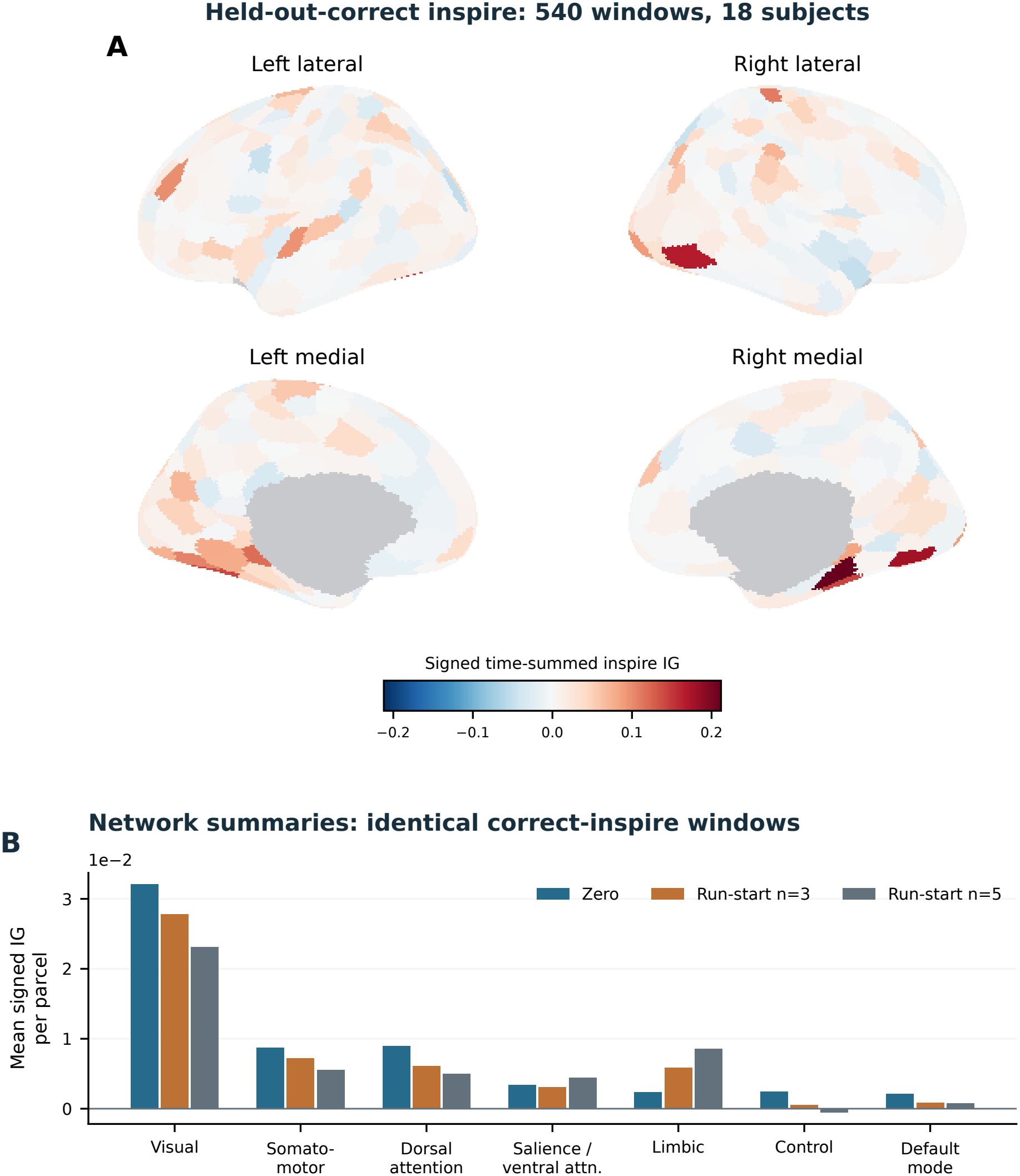
Full-model inspire maps and reference sensitivity. All panels use the 400-parcel early-target design model and 540 held-out correct-inspire windows from 18 participants. (A) The signed time sum of all-zero reference IG is averaged within participant, then equally across participants. Red and blue indicate positive and negative contributions. All four hemisphere views share one symmetric scale. Gray marks the medial wall. (B) Signed network means per parcel for zero, *n* = 3, and *n* = 5 run-start references on the same windows and contributors. Both attribution signs are retained.

## J Additional MRI acquisition and preprocessing details

Functional data were acquired at Stanford University’s Center for Cognitive and Neurobiological Imaging (CNI) on a 3 T GE SIGNA UHP scanner with a 32-channel head coil, using a multi-echo echo-planar sequence with Hyperband multiband acceleration (factor 4) and in-plane parallel imaging acceleration (factor 2). Four echoes were acquired (TE = 14.8, 39.92, 65.04, and 90.16 ms) with TR = 2 s, flip angle 67°, and 2.4 mm isotropic voxels (90×90 matrix, 216 mm field of view, 60 axial slices). Each retained run comprised 270 volumes (9 min).

Each echo was slice-timing corrected with AFNI 3dTshift [8] and processed with tedana for multi-echo combination, ICA-based denoising, and curve-fit T2* estimation [9, 15, 16] before head-motion realignment. Data were converted to BIDS and processed using fMRIPrep 20.2.5 [10], including FreeSurfer-based anatomical processing, susceptibility distortion correction, boundary-based coregistration, mcflirt head-motion estimation and correction, and resampling to MNI152NLin6Asym and MNI152NLin2009cAsym space.

Post-processing using XCP-D 0.3.2 [19] included mean centering, linear detrending, and regression of 36 nuisance parameters comprising six motion parameters, mean global, white matter, and cerebrospinal fluid signals, their temporal derivatives, and quadratic expansions. Volumes with framewise displacement greater than 0.2 mm were excluded from nuisance regression and subsequently interpolated in the residual time series. No volumes were removed from the retained runs.

Mean framewise displacement was 0.038 mm (SD = 0.026 mm; participant range 0.016–0.105 mm). Maximum absolute translation from the reference volume was below 1.83 mm in every participant, and maximum framewise displacement was 2.01 mm. On average, 2.0% of volumes per participant (range 0–10.7%) exceeded the 0.2-mm threshold and were interpolated.

Regional time series were extracted using Nilearn’s NiftiLabelsMasker and the 400-parcel Schaefer atlas [23], with seven-network assignments [28].

## K Annotation procedures and codebooks

### K.1 Action annotations

Action labels were manually coded from screen recordings of participants’ interactions with the sketching tablet. A researcher identified the timestamps corresponding to each action and assigned the appropriate category (Table S11). A separate member of the research team manually reviewed every timestamp and its alignment with the video. Initial task instructions were coded as a separate category and excluded from classification.

### K.2 Design-state annotations

Design-state labels were derived from a post-scan retrospective think-aloud session lasting approximately 1.5 h per participant, conducted over Zoom. Participants watched screen recordings of their own sketching behavior and described different moments of their design process.

The session transcripts were prepared for manual coding. Participant and researcher names and automatic Zoom timestamps were removed. The researcher’s task instructions and end-of-problem rating questions were removed, retaining only the summary questions concerning frustration and excitement. Labeled breaks were inserted between problems, between runs 1 and 2, and before each set of summary questions. Transcription errors and truncated sentences were corrected. Utterances that provided no information about the design process (e.g., “wait, what was I doing here?”) were removed, and related statements were grouped into segments for coding.

**Table S11:** Action codebook. Actions were coded from the screen recording based on what the participant was doing on the tablet. Initial task instructions were coded separately and excluded from classification.

| Action | Definition |
|---|---|
| *write* | Writing text on the sketch pad |
| *sketch* | Drawing on the sketch pad |
| *new page* | Tapping the new page button |
| *view problem* | Tapping the view problem button and looking at the instructions page |
| *back* | Tapping the back button and going back through previous sketches |
| *stall* | None of the above actions |

During the retrospective think-aloud session, the video’s playback timestamp was visible while the participant described each moment. Because video recording began at the start of the scan, video timestamps corresponded directly to scan time. A researcher used these timestamps to assign each segment a time interval and a design-state category (Table S12). A separate member of the research team manually reviewed every timestamp and its alignment with the video.

Design-state annotations therefore refer to the time of the original sketching behavior being described, rather than the time of the retrospective verbal report. Each annotation interval was mapped onto the corresponding 2-s TRs. Content that could not be assigned to a design-state category was coded as *na* (unknown) and excluded from the classification vocabulary.

### K.3 Relationship between annotation streams

The action and design-state annotation streams provide complementary descriptions of the same continuous design activity. Action annotations characterize observable interactions with the sketching tablet, whereas design-state annotations characterize the design process as described by participants during retrospective think-aloud sessions.

The analyzed action vocabulary comprises six classes, and the design-state vocabulary comprises 15 classes. Although the category *sketch* appears in both vocabularies, the two labels were derived independently from their respective annotation sources and are not assumed to align perfectly. The two annotation streams may share behavioral and cognitive information and should not be interpreted as statistically independent descriptions of the design process.

**Table S12:** Design-state codebook. Design states were assigned to segments of the retrospective think-aloud transcript. Content that could not be assigned to a category was coded as *na* (unknown) and excluded from classification.

| Design state | Definition |
|---|---|
| *read* | Reading or rereading the task instructions |
| *label* | Writing with no idea development |
| *sketch* | Sketching or planning a sketch |
| *start* | Thinking about the problem in general, including sketches of the general problem space |
| *search* | Trying to think of a new idea within the specific problem space |
| *stop* | Moving on; no more ideas in this problem space |
| *commit* | A new idea is had and committed to |
| *develop* | A sub-idea or addition to a larger idea; fleshing out or sketching a vague idea |
| *identify* | Reframing, or switching to another part of the problem space or a different perspective; identifying a new problem |
| *review* | Revisiting old ideas or referencing images |
| *inspire* | Going back to the problem for inspiration |
| *stuck* | No ideas at all after having exhausted many ideas |
| *reflect* | Self-judgment about an idea |
| *tablet* | Figuring out the tablet; pressing the tablet button |
| *recall* | Remembering an idea from a break or from earlier |

